# Plant homologs of insect chemosensory receptors reveal structural and functional variation in an ancient ion channel family

**DOI:** 10.64898/2026.12.19.775180

**Authors:** Xiao Fan, Nathaniel J. Himmel, Réjane Carron, Beth Graczyk, Dietmar Geiger, Lukas Eeckhaut, Richard Benton, Tonni Grube Andersen, Vanessa Ruta

**Author notes:** Nathaniel J. Himmel and Réjane Carron contributed equally to this work. Co-corresponding authors. Richard Benton, Tonni Grube Andersen Vanessa Ruta.

## Abstract

Seven-transmembrane domain ion channels (7TMICs) constitute an ancient superfamily that spans the tree of life, from bacteria to humans. Yet our understanding of their structure and function derives from just a single branch of this superfamily—the insect odorant and gustatory receptors—which share a conserved mode of ligand-dependent gating despite extensive expansion and sequence diversification. Here we characterize plant 7TMICs, named STMICs, which diverged from the progenitor of insect chemoreceptors over a billion years ago. STMICs are broadly distributed across green plants, where each species encodes a small number of deeply conserved paralogs that are expressed in diverse tissues. In *Arabidopsis thaliana*, guard cell-expressed STMICs localize to intracellular membranes and contribute to light- and abscisic acid-dependent regulation of the stomatal aperture. Single-particle cryo-electron microscopy structures of four *A. thaliana* STMICs reveal that they retain the tetrameric organization and quadrivial pore of insect homologs. However, the structural elements that control gating in insect chemoreceptors are profoundly altered: STMICs lack the canonical ligand-binding pocket, and the hydrophobic gate controlling ion flux is replaced by a wide entryway that lacks an apparent constriction. Instead, these plant receptors appear to be regulated by a charged intracellular loop that projects into their lateral conduit, where electrostatic interactions position it to act as a tethered pore blocker. Together, these findings highlight the unexpected versatility of this ancient ion channel architecture, suggesting that insect chemoreceptors represent just one of many structural and functional variations within the 7TMIC family.

## Introduction

Insects detect environmental chemicals using a family of ligand-gated ion channels – comprising odorant receptors (ORs) and gustatory receptors (GRs) – which exhibit no homology to the chemoreceptors of other species^1–6^. ORs and GRs were thus initially proposed to have emerged in insects as an evolutionary innovation for contending with the complexity of the chemical world^1,5^. This molecular solution has proven remarkably successful. With the extraordinary radiation of insects, these receptors have undergone extensive expansion and sequence diversification to allow each species to detect the chemical cues relevant to its ecological niche, ultimately emerging as one of the largest ion channel families in nature^6^.

Structural analyses of ORs and GRs indicate that, despite their striking sequence variation, these receptors display remarkable conservation in both their overall architecture and the structural logic through which ligand binding is transduced into channel gating^7–14^. ORs and GRs form tetramers in which the four subunits encircle a central ion pathway^13^. Each subunit contains seven transmembrane helices (S1–S7), with S1–S6 arranged to form a ligand-binding pocket embedded within the membrane plane, whereas S7 contributes to the ion-conduction pathway and its hydrophobic gate^12,13^. Variation in chemical tuning across insect chemoreceptors arises through alterations to the ligand-binding pocket. By contrast, the conformational changes induced upon ligand binding to gate the pore are conserved^7–12,15^.

Recent advances in protein structure prediction have led to the discovery of structural homologs of ORs and GRs across the tree of life, encompassing prokaryotes, vertebrates and plants, despite sharing little or no detectable primary sequence similarity^16–18^. The immense diversity of insect chemoreceptors thus represents only one branch of an ancient protein superfamily, collectively referred to as seven-transmembrane domain ion channels (7TMICs). However, whether distant 7TMIC homologs retain the fundamental ion channel architecture and gating mechanism of insect chemoreceptors remains unknown. Plants offer a particularly compelling system to address this question, as their vast evolutionary divergence from insects places the 7TMIC fold in a fundamentally different biological context. Here, we investigate the evolution, expression, structure and *in vivo* function of plant 7TMICs, which we name STMICs (seven transmembrane domain ion channels). Together, these analyses reveal how a shared protein scaffold can be repurposed for distinct functions and cellular contexts, suggesting that the remarkable phylogenetic breadth of this family is matched by its mechanistic and functional diversity.

## Results

### STMICs form small, deeply conserved subfamilies across plants

Plant STMICs were initially identified as proteins assigned to the Domain of Unknown Function 3537 (DUF3537), prior to protein prediction methods revealing them to be homologs of insect chemoreceptors^16–19^. STMICs belong to eukaryote-specific Class A branch of 7TMICs, which encompass ORs and GRs, as well other diverse homologs in animals and unicellular eukaryotes^17^ (**Fig. 1a, Extended Data Fig. 1**). To shed light on the evolutionary history of STMICs, we identified homologs across green plants (*Viridiplantae*; see Methods). Whereas most individual insect species possess tens to hundreds of ORs and GRs^6^, most plants harbor only 1-10 *STMIC* genes, although a few exceptional seed-bearing plant species (Spermatophytes) encode up to ∼20 paralogs (**Fig. 1c**). Phylogenetic analyses (**Fig. 1b and Extended Data Fig. 1**) reveal that STMICs descend from a single ancestral Class A 7TMIC in the last common *Viridiplantae* ancestor. A gene duplication event in a common *Streptophyta* ancestor led to two major divisions – Clade I and Clade II – whose retention varies substantially across plants (**Extended Data Fig. 2**). Clade I was lost in an early ancestor of most flowering plants (*Angiospermae*). Thus, the majority of STMIC diversity in extant land plants derives from taxon-specific duplications and losses within Clade II. Consistent with this pattern, the six STMICs in the model plant *Arabidopsis thaliana* are all part of Clade II and emerged through a series of gene duplication and loss events specific to *Spermatophytes*, *Pentapetalae* and *Brassicaceae* (**Extended Data Fig. 1,2**). Based on these phylogenetic relationships, we named the *A. thaliana* paralogs STMIC1, STMIC2, STMIC3A and STMIC3B, and STMIC4A and STMIC4B.

**Fig. 1.**
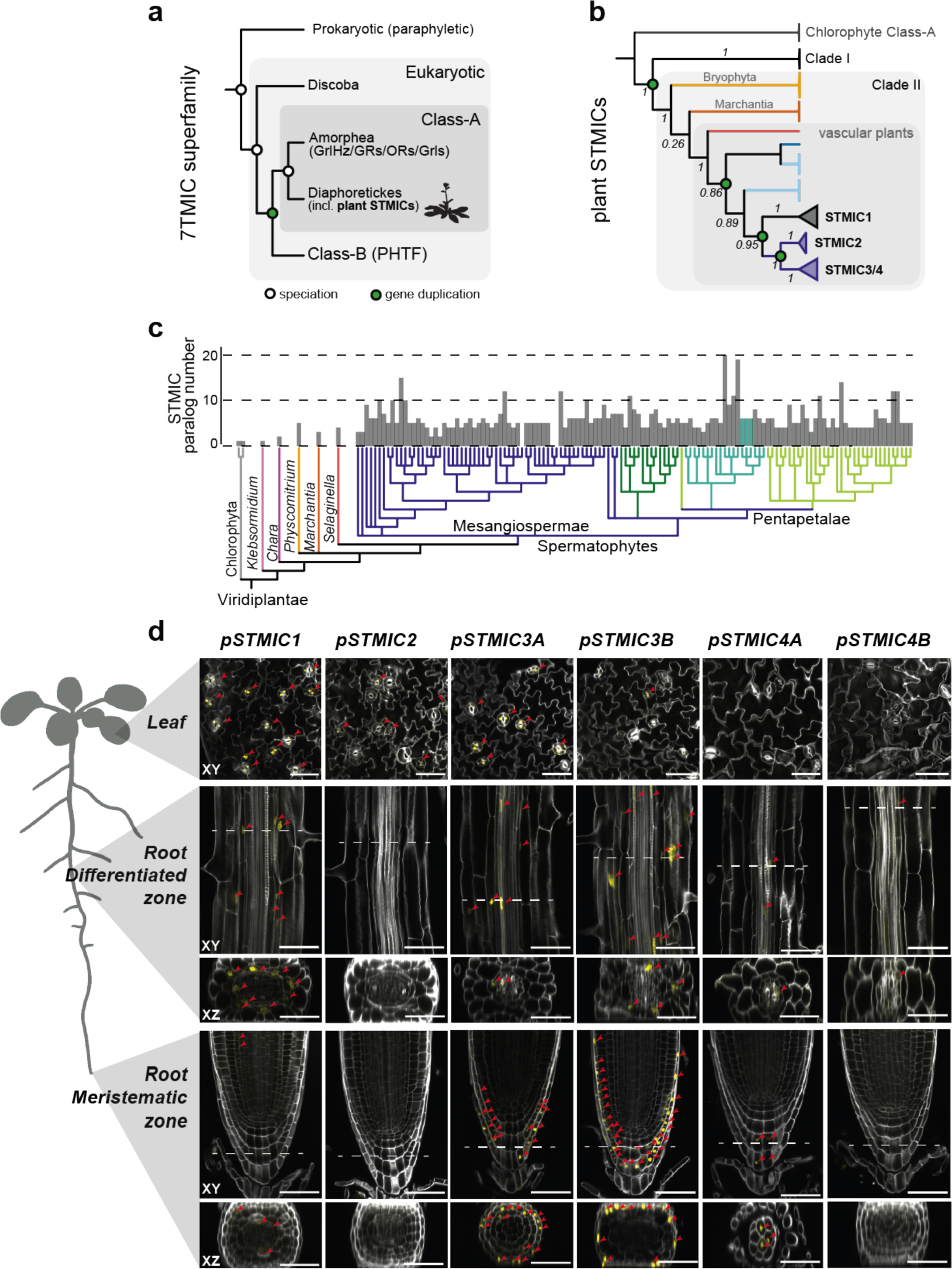
STMICs are a conserved plant family of Class-A 7TMICs with tissue-specific expression in *A. thaliana*. **a,** Schematic phylogeny of the 7TMIC superfamily (adapted from ref. 16). Eukaryotic 7TMICs comprise Class-A and Class-B (PHTF) families. Class-A includes the Amorphea receptors (GRs/ORs/Grls (gustatory receptor-like receptors)) and the Diaphoretickes homologues, which include the plant STMICs. Green circles label gene duplications. Here and elsewhere, “Bryophyte” refers to *Sphagnum*, *Ceratodon*, and *Physcomitrium*, and excludes Marchantia, in accordance with NCBI taxonomy; see **Extended Data** Fig. 2 for details. **b,** Schematic phylogeny of plant STMICs. A duplication in a streptophyte ancestor gave rise to Clade I and Clade II. Clade I was lost early in angiosperm evolution, and all *A. thaliana* paralogs belong to Clade II, arising through duplications within seed plants. Collapsed triangles mark the *A. thaliana* STMIC1, STMIC2 and STMIC3/4 lineages. Numbers at nodes give branch support (aBayes); branch colors indicate taxonomy as in **c**. Open circles, speciation; green circles, gene duplication. **c,** Number of STMIC paralogs in representative Viridiplantae species, arranged on a species tree, with branches colored by taxonomic group. Most species encode about six paralogs; a few seed plants encode up to about 20. Teal bars indicate STMICs from *A. thaliana/Brassicaceae*. **d,** Expression of STMIC transcriptional reporters (pSTMIC::NLS-3×mVenus, yellow) in 7-day-old seedlings. Cell walls are stained with calcofluor white (grey). Images show leaf epidermis (XY) and the differentiated and meristematic zones of the root (XZ cross-sections and XY longitudinal sections). Dashed lines in XY images mark the position of the corresponding XZ section. Red arrowheads indicate reporter-positive nuclei. Scale bars, 50 µm.

The small size of *STMIC* repertoires is accompanied by marked sequence conservation. Across *Viridiplantae*, STMIC homologs average ∼35% pairwise sequence identity, compared with ∼13% across *Drosophila melanogaster* ORs and GRs^17^. Although sequence similarity declines over longer evolutionary distances, this divergence is far less pronounced than for insect chemoreceptors, where orthologous relationships are typically difficult to identify. For example, the sole STMIC encoded by the green alga *Klebsormidium nitens* shares ∼21% sequence identity with streptophyte STMICs despite their common ancestor dating back nearly one billion years. This broad conservation implies significant evolutionary constraints on the overall architecture and function of plant STMICs.

### STMICs are expressed in diverse tissues

As a first step toward defining the cellular expression patterns of STMICs, we surveyed public single-cell RNA sequencing (scRNA-seq) datasets from *A. thaliana*. Individual *STMIC*s display distinct but overlapping expression patterns that encompass leaves (particularly guard cells of the stomatal complex), roots, cotyledons and anthers (**Table S1**). To investigate these expression patterns further, we generated promoter-based transcriptional reporter lines to drive expression of nuclear-localized mVenus (**Fig. 1d**). Transcriptional activity of *STMIC1* and *STMIC2* was strongly enriched in guard cells, whereas *STMIC3A* and *STMIC3B* were more broadly expressed, including in root and vascular tissues, as well as the lateral root cap. By contrast, *STMIC4A* and *STMIC4B* appeared weakly expressed, primarily within root tissues.

Examination of available transcriptional datasets from other plant species suggest that the guard cell expression of *STMICs* is conserved across divergent lineages. In *Brassica rapa* (field mustard; last common ancestor with *A. thaliana* ∼21 Mya), all three *STMIC3A* paralogs are expressed in guard cells. In the mature leaf of *Zea mays* (corn; last common ancestor ∼160 Mya), *STMIC2* is expressed in guard cells, *STMIC1* in both guard cells and subsidiary cells (which are also part of the stomatal complex^20^), and a *STMIC3/4* ortholog exclusively in subsidiary cells (**Extended Data Fig. 3**). Thus, despite significant evolutionary distances and lineage-specific differences in the implicated paralogs, STMIC expression remains consistently associated with stomatal complexes, suggesting a conserved role in regulating gas exchange.

### STMICs localize to the intracellular membranes of guard cells

To investigate the subcellular localization of STIMCs, we generated N-terminally linked mCitrine–STMIC fusions driven by the native promoter regions of each *STMIC* gene. Consistent with the transcriptional expression patterns (**Fig. 1d**), STMIC1, STMIC2 and STMIC3A fusions were detected in guard cells, while STMIC3A, STMIC3B and STMIC4A fusions showed signal in roots (**Extended Data Fig. 4a**). mCitrine-STMIC1-labeled membranes surrounded the nucleus, suggestive of endoplasmic reticulum or other endomembrane localization, while mCitrine-STMIC2 and mCitrine-STMIC3A labelled invaginated membrane structures, which likely reflect a tonoplast localization (**Fig. 2a, Extended Video 1-3**). These observations are consistent with *in silico* predictions that STMICs are broadly distributed across internal membranes, in contrast to the predominantly plasma membrane localization predicted for insect chemoreceptors and other animal 7TMICs (**Extended Data Fig. 4b**).

**Fig. 2.**
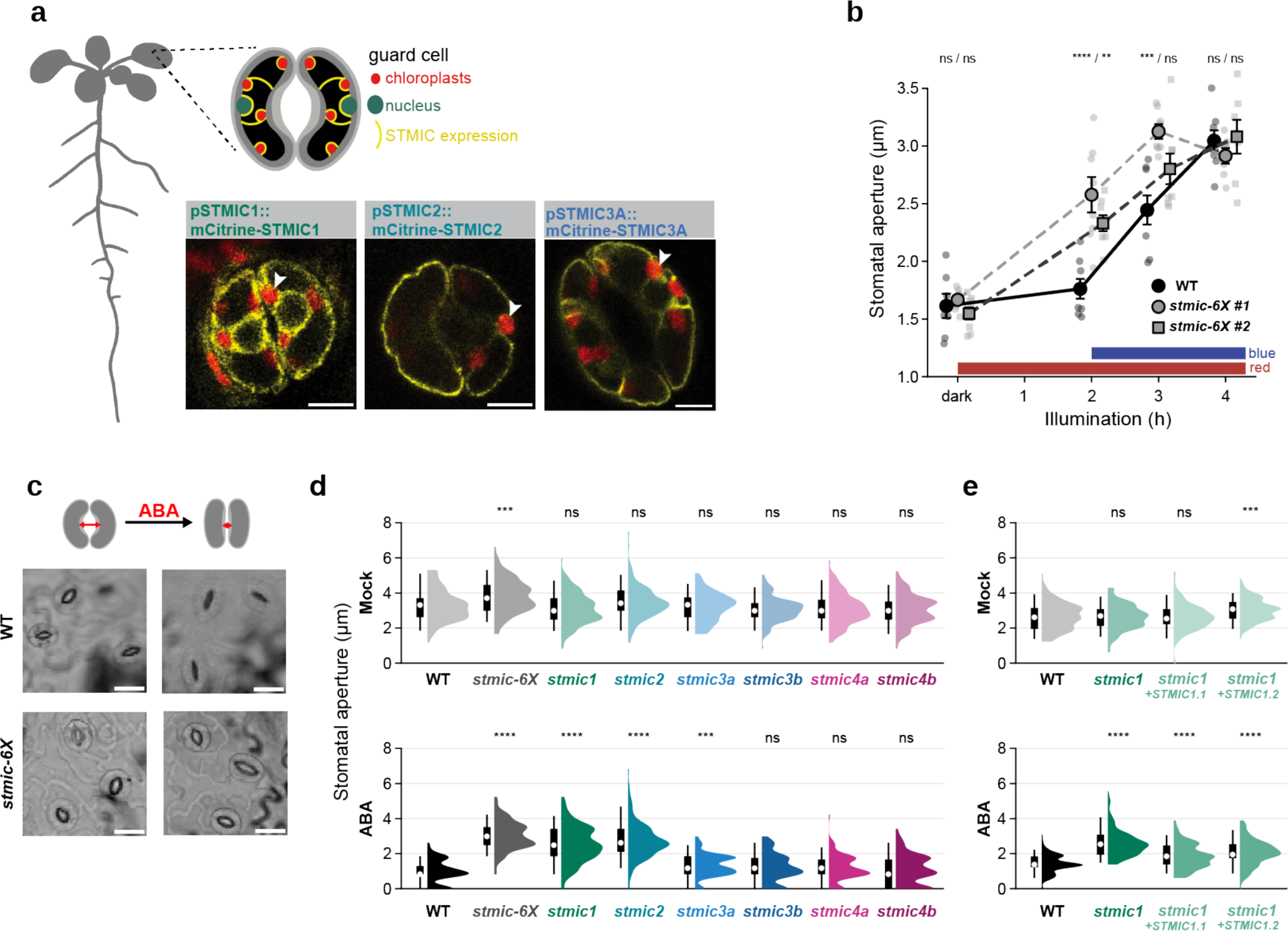
STMICs localize to intracellular membranes of guard cells and regulate stomatal aperture. **a**, Subcellular localization of STMICs in guard cells. Left, schematic of an *A. thaliana* seedling and a stomatal guard-cell pair. Right, representative confocal images of guard cells from 7-day-old seedlings expressing N-terminal mCitrine fusions of STMIC1, STMIC2 and STMIC3A under their native promoters (yellow, mCitrine; red, chloroplast autofluorescence). mCitrine–STMIC1 labels membranes surrounding the nucleus, consistent with endoplasmic reticulum localization. mCitrine–STMIC2 and mCitrine–STMIC3A label invaginated membranes characteristic of the tonoplast. White arrowheads, chloroplasts. Scale bars, 5 µm. **b**, Light-induced stomatal opening in epidermal peels from wild-type plants and two independent *stmic* sextuple mutant lines (*stmic-6X* #1 and #2). Peels were kept in darkness and then illuminated with red light (red bar), followed by red plus blue light (blue bar). Time is measured from the onset of red light. Blue light was added after 2 h. Small gray symbols show mean stomatal apertures for individual leaves. Large symbols show the mean ± s.e.m. across leaves (*n* = 7–8 leaves per genotype and time point). At each time point, each mutant line was compared with wild type using Dunnett’s test, with the leaf as the experimental unit. Asterisks give significance for *stmic-6X* #1 / #2: ns, not significant; **P < 0.01; ***P < 0.001; ****P < 0.0001. **c**, ABA-induced stomatal closure. Top, schematic. Bottom, representative bright-field images of epidermal peels from wild-type and *stmic-6X* plants before (left) and after (right) treatment with 10 µM ABA for 2 h. Scale bars, 25 µm. Red arrows indicate stomatal aperture distance quantified in **(d)**. **d**, Stomatal apertures of wild type, *stmic-6X* (line #1) and the six single *stmic* mutants under control conditions (Mock, top) and after ABA treatment (bottom). Half-violins show the kernel density of individual stomatal apertures, scaled to equal maximum width and truncated at the observed range. Box plots show the median (white dot), the interquartile range (box) and the 5^th^–95^th^ percentiles (whiskers). n = 95–135 stomata per genotype and condition, from 7-8 plants. Within each condition, each mutant was compared with wild type by a two-sided Mann–Whitney *U* test, with individual stomata as replicates and Holm correction across the seven mutants: ns, not significant; ***P < 0.001; ****P < 0.0001. **e**, Complementation of *stmic1*. Stomatal apertures of wild type, *stmic1* and two independent *stmic1* lines expressing STMIC1 (+STMIC1.1 and +STMIC1.2) under control conditions (Mock, top) and after ABA treatment (bottom), displayed as in **d**. n = 103–142 stomata per genotype and condition, from 7-8 plants. Asterisks show comparisons with wild type within each condition (two-sided Mann–Whitney *U* test, Holm-corrected across the three genotypes): ns, not significant; ***P < 0.001; ****P < 0.0001. After ABA treatment, both complemented lines also had significantly smaller apertures than *stmic1* (P = 2 × 10⁻¹¹ and 6 × 10⁻⁷, respectively; same test), indicating partial restoration of ABA-induced closure. Wild-type controls in **d** and **e** come from independent experiments.

### STMICs regulate stomatal dynamics

To explore the function of STMICs, we obtained *A. thaliana* T-DNA insertion lines for each of the six *STMIC* genes. Through a combination of genetic crossing and CRISPR-Cas9-mediated genome editing, we also generated two independent sextuple mutants carrying deleterious insertions in all *STMIC* paralogs (**Extended Data Fig. 5a**). Both sextuple mutant lines were viable and fertile. We further examined the growth of one of these lines (*stmic-6X #1*) and found that rosette fresh weight was comparable to that of wild-type plants under control, high-salt and drought conditions (**Extended Data Fig. 5b,c**). Thus, in these assays, STMICs appear dispensable for plant development and growth.

Stomata regulate gas exchange between plants and the atmosphere through changes in guard-cell turgor, driven by coordinated ion flux across the plasma membrane and tonoplast and resulting osmotic movement of water^21–23^. The intracellular localization of STMICs in guard cells raises the possibility that they contribute to controlling stomatal movements. To explore this, we examined stomatal responses to red and blue light, which are key environmental cues that promote stomatal opening through distinct pathways^24^. Red light drives a slow photosynthesis-dependent opening^25^, whereas the addition of blue light to this background triggers rapid phototropin-dependent opening through activation of the plasma membrane H⁺-ATPase^26,27^. We compared stomatal responses to red light followed by combined red and blue-light illumination in isolated epidermal peels from wild-type plants and the two sextuple mutant lines. Apertures were comparable across genotypes in darkness, but both mutant lines displayed significantly larger apertures after two hours of red-light illumination (**Fig. 2b**). Following the addition of blue light, stomatal apertures gradually converged across genotypes, becoming statistically indistinguishable after two hours of combined illumination. STMICs thus appear to influence the progression of light-induced stomatal opening without appreciably affecting the final aperture.

The accelerated opening of sextuple mutant stomata suggests that STMICs normally restrain guard cell turgor, a physiological role that may be most apparent during stomatal closure. We therefore treated leaf epidermal peels with abscisic acid (ABA), a phytohormone that promotes stomatal closure by affecting ion redistribution, vacuolar pH, and loss of guard-cell turgor. Following ABA treatment, stomatal apertures were significantly larger in the sextuple mutant than in the wild-type (**Fig. 2c,d**). Unlike the transient differences observed during light-induced opening, this defect persisted at steady state, allowing us to more readily assess the contributions of individual STMIC paralogs. Loss of *STMIC1* or *STMIC2* alone largely recapitulated the sextuple mutant phenotype (**Fig. 2d**). Stomatal apertures were also slightly but significantly larger in STMIC3A mutants in response to ABA treatment, whereas the remaining single mutants did not differ significantly from wild-type plants (**Fig. 2d**). Transgenic expression of *STMIC1* in the *stmic1* background restored ABA-induced closure, albeit only partially (**Fig. 2e**). Thus, STMIC1 and STMIC2, the two paralogs most selectively expressed in guard cells, are required for the complete ABA response, revealing a role for STMICs in regulating stomatal dynamics.

### A conserved tetrameric 7TMIC architecture

Given the distinct subcellular localization and physiological roles of STMICs, we next asked whether they retain the same structural architecture of insect chemoreceptors. We determined the single-particle cryo-EM structures of four *A. thaliana* paralogs representing each of the four distinct branches of this clade— STMIC1 (to 2.4 Å resolution), STMIC2 (2.4 Å), STMIC3A (2.3 Å), and STMIC4A (3.4 Å) **(Extended Data Fig. 6,7; Table S2)**. All four STMICs exhibit the tetrameric architecture characteristic of insect ORs and GRs^7–11,13^, in which four subunits are arrayed like a pinwheel, projecting laterally away from a central pore and tethered together by a small tightly packed intracellular anchor domain (**Fig. 3a,b**). As in ORs and GRs, each STMIC subunit contains seven transmembrane segments, including an amino-terminal re-entrant loop preceding S1, extended S3–S6 helices, and a bipartite S7 helix (divided into S7a and S7b) positioned along the channel’s fourfold axis (**Fig. 3c**). The cytoplasmic extensions of S3–S6 assemble with S7a to form the anchor domain, a conserved structural element that mediates the majority of inter-subunit contacts in both STMICs and insect chemoreceptors. While the residues forming the anchor domain vary, its structure is broadly conserved (**Extended Data Fig. 8**) including multiple tiers of polar interactions surrounding the central four-fold axis that stabilize the tetrameric assembly. STMICs also share the distinct quadrivial pore of insect chemoreceptors, in which a single inlet opens into a large cavity at the center of the membrane and branches into four wide (∼3.5 Å in radius) lateral conduits formed at the interfaces between subunits (**Fig. 3e,h, Extended Data Fig. 9**). Thus, STMICs adopt a similar topology and quaternary organization as ORs and GRs, underscoring that the tetrameric architecture of this family has been maintained across eukaryotic lineages, despite over a billion years of evolutionary divergence.

**Fig. 3.**
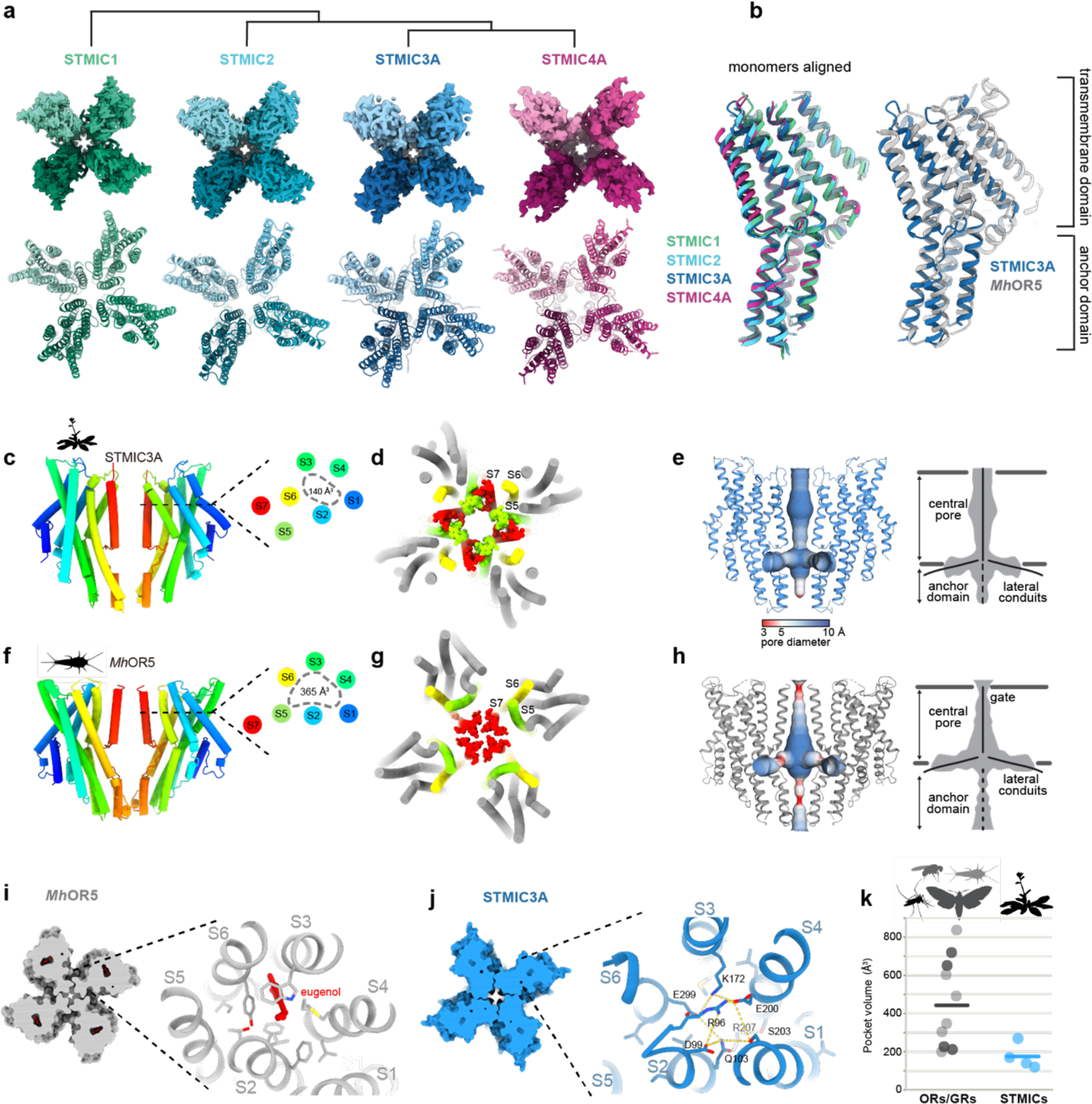
Structural analysis of *A. thaliana* STMICs reveals both conserved and divergent features relative to insect ORs. **a**, Cryo-EM structures of four *A. thaliana* STMICs (STMIC1, STMIC2, STMIC3A and STMIC4A), arranged according to their phylogenetic relationships (top). Each forms a homotetramer. Cryo-EM maps (top) and atomic models (bottom), with each subunit in a different shade. **b**, Superposition of single subunits. Left, the four STMICs. Right, STMIC3A (blue) and jumping bristletail *Machilis hrabei* OR5 (*Mh*OR5; grey, PDB 7LID^12^). The transmembrane and anchor domains are indicated. **c, f**, Single subunits of STMIC3A (**c**) and *Mh*OR5 (**f**), colored from N terminus (blue) to C terminus (red). Right, the arrangement of S1–S7 in a cross-section at the level of the canonical ligand-binding pocket (dashed line). The pocket is outlined, with its calculated volume noted. **d, g**, The extracellular end of the pore in STMIC3A (**d**) and *Mh*OR5 (**g**), viewed from the extracellular side. S5, S6 and S7 are colored green, yellow and red; other helices are grey. Spheres show side chains within 5 Å of adjacent subunit. In MhOR5, S7b residues from the four subunits come together to form the extracellular gate. In STMIC3A, S7b interacts with the S5 from an adjacent subunit. **e, h**, Permeation pathways of STMIC3A (**e**) and *Mh*OR5 (**h**) calculated with HOLE^57^, shown on two opposing subunits (left) and as a schematic (right) indicating the central pore, anchor domain and lateral conduit. *Mh*OR5 has a constriction at the extracellular gate that is absent in STMIC3A. **i, j,** Cross-sections through the tetramers at the level of the ligand-binding pocket, shown as surfaces, for *Mh*OR5 (**i**) and STMIC3A (**j**), with an enlarged view of one subunit. In *Mh*OR5, the odorant eugenol (red) is bound in the pocket between S2–S6. In STMIC3A the equivalent region is occupied by a network of polar side chains (R96, D99, Q103, K172, E200, S203, R207 and E299). Dashed yellow lines, hydrogen bonds and salt bridges. **k**, Volumes of the canonical ligand-binding pocket in insect odorant and gustatory receptors (ORs/GRs, n = 10 structures). Structures analyzed included *Apocrypta bakeri* Orco (PDB:6C70), *Aedes aegypti* OR10 (PDB 8V02), Anopheles gambiae OR28 (PDB 8V3D), Acyrthosiphon pisum OR5 (PDB 8Z9A), *Drosophila melanogaster* OR67d (PDB 9VQP), *Machilis hrabei* OR5 (PDB 7LID), *D. melanogaster* GR64a (PDB 8ZE2 and 8JMH), *Bombyx mori* GR9 (PDB 8UVU) and *D. melanogaster* GR43a (PDB 8JMA) and in STMIC1, STMIC2, STMIC3A and STMIC4A. Each point is one structure; bars indicate means. Volumes were calculated with FPocket^56^.

### STMICs lack the canonical pocket and gate of chemoreceptors

Despite the broad structural conservation of the 7TMIC scaffold, STMICs and insect chemoreceptors display several key differences in the organization of their transmembrane helices, with important potential consequences to their function. In ORs and GRs, the S2-S6 helices traverse the membrane at oblique angles and diverge within the outer membrane leaflet to form a clearly defined pocket where ligands bind (**Fig. 3f,g,i, Extended Data Fig. 10e–g**). The transmembrane helices of STMICs instead adopt a more parallel organization, forming a compact bundle (**Fig. 3b,c**). In addition, S5 tilts away from the other helices, resulting in a cavity that is substantially smaller than the ligand-binding pockets of experimentally determined ORs and GRs and is enclosed by only four helices rather than the five that define the canonical chemoreceptor pocket (**Fig. 3c,d,j**). Beyond its reduced size, the STMIC cavity also differs in chemical character. Whereas divergent residues define the binding pockets of ORs and GRs, conferring each receptor with its distinct chemical tuning, the STMIC cavity is formed by polar and charged residues that participate in an extensive electrostatic network linking the surrounding helices. Conservation of these residues across plant lineages (**Extended Data Fig. 11**) suggests that this region is under strong structural constraint, potentially stabilizing the local arrangement of the transmembrane helices. Consistent with this idea, individual STMIC subunits are nearly superimposable across all four structures (**Fig. 3b**, mean Cα RMSD relative to STMIC3A, 1.0 Å over 180-260 core pairs), whereas the tetramers differ in the relative orientations of their subunits (**Extended Data Fig. 10b–d,** 2.1 Å over the same residues). Thus, the structural variation among STMICs arises primarily from rigid-body movements between subunits rather than rearrangements within an individual subunit.

The distinct geometry of the transmembrane helices in STMICs (**Fig. 3b**) also alters the architecture of their putative ion-conduction pathway. In insect chemoreceptors, contacts formed between subunits within the membrane are sparse and mediated primarily by the pore-lining S7b helices (**Fig. 3f,g**), that in the closed state, coalesce at the extracellular surface to form a narrow central hydrophobic constriction that gates ion flow. Despite their extensive sequence variation, ligand binding induces a similar set of conformational rearrangements in ORs and GRs that are propagated via S5 to S7b to dilate the pore (**Extended Data Fig. 10e**). While the S7b of ORs and GRs retains interactions with S5 of the same subunit in both the closed and open states, it is otherwise relatively isolated from the surrounding transmembrane helices, providing the conformational freedom required for ligand-dependent gating. In STMICs, by contrast, S5 and S7b tilt in opposite directions relative to one another, enabling these helices to form extensive contacts between adjacent subunits (**Fig. 3c,d**). This intertwined arrangement replaces the central hydrophobic constriction that gates chemoreceptors with a wide (∼9 Å) entryway, creating an apparently continuous permeation path through the membrane. Thus, while STMICs maintain the architecture of the quadrivial pore, two of the key structural elements that mediate chemoreceptor gating—the ligand-binding pocket and the mobile S7b gate—are engaged in distinct interactions that appear to limit their conformational flexibility, pointing to a fundamentally different mechanism for controlling ion flow.

### Structural evidence for a distinct gating mechanism in STMICs

Where might an alternative gate reside within STMICs? Topology predictions indicate that the broader 7TMIC family displays significant variation in the intracellular loops connecting their transmembrane helices^18^. The loop between the S6 and S7 helices is significantly longer in STMICs than in insect ORs and GRs (**Fig. 4a**), identifying it as a distinct structural elaboration of the plant family. This elongated loop, referred to here as cytoplasmic loop 3 (CL3), was particularly well resolved in the STMIC3A structure, allowing us to define its backbone and side-chain positions for 30 consecutive residues. Strikingly, the CL3 of each subunit projects into the mouth of the adjacent lateral conduit, where extensive electrostatic interactions stabilize the loop in a conformation that would physically occlude the ion permeation pathway (**Fig. 4b,c**). The resolved stretch of the CL3 contains 10 acidic residues (Glu372, Asp374, Glu376, Asp377, Asp380, Glu381, Glu382, Asp383, Asp384, Asp386) that interact with an array of basic residues lining the conduit, whose walls are formed by the S6 of the same subunit and S5 of the adjacent subunit (**Fig. 4b-d**). Notably, most of these acidic residues appear to form salt bridges with basic residues on S5 of the neighboring subunit (**Extended Data Fig. 12b**), drawing the loop across the diameter of the conduit to form a tightly fitted occlusion.

**Fig. 4.**
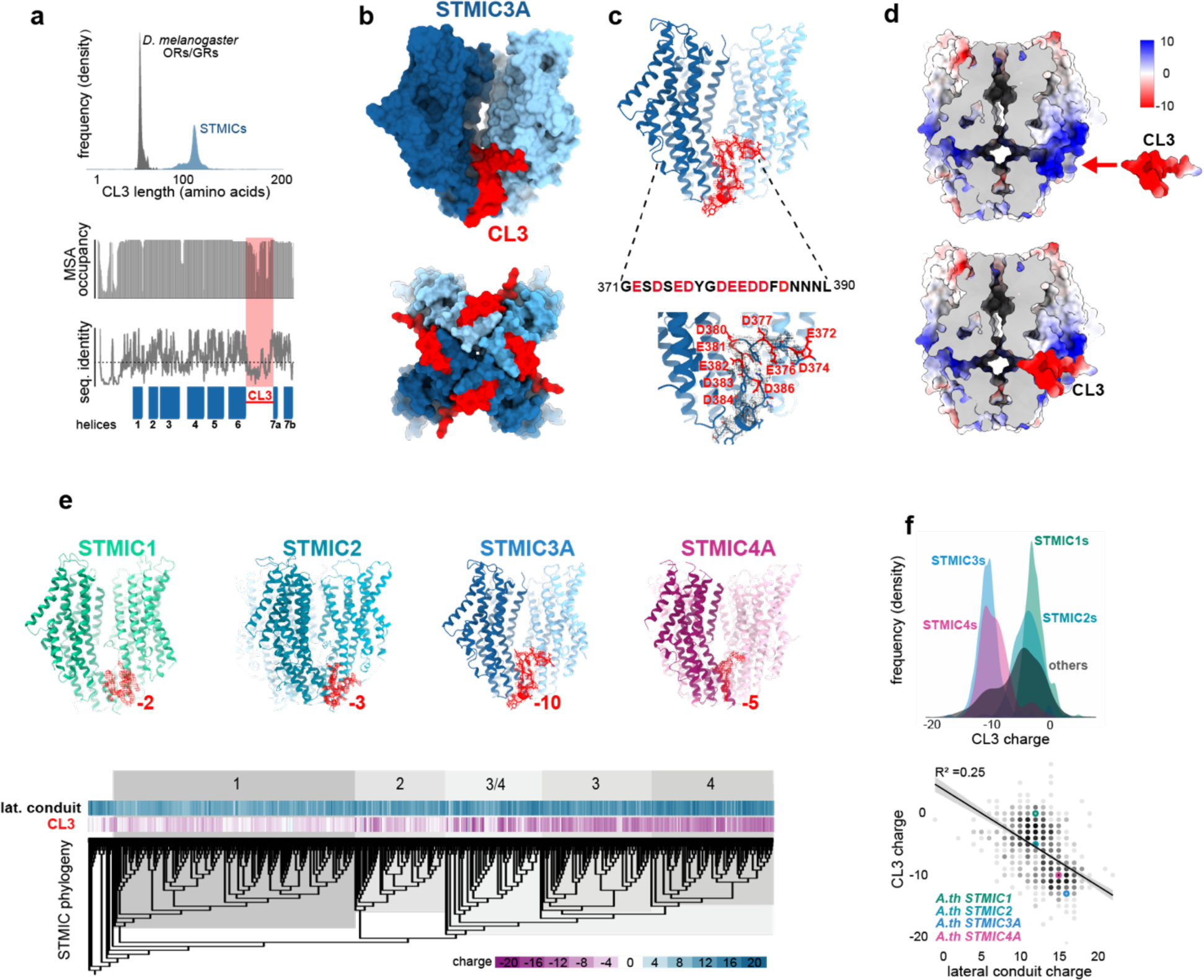
An extended cytoplasmic loop occludes the lateral conduit of STMICs. **a**, Top, distribution of lengths of cytoplasmic loop 3 (CL3) (between S6 and S7) in STMICs (blue) and in *D. melanogaster* ORs and GRs (grey). Bottom, alignment occupancy and pairwise sequence identity along the STMIC multiple sequence alignment, with helices S1–S7b marked below. CL3 (shaded red) is long and poorly conserved compared with the flanking transmembrane helices. Dotted line, mean pairwise identity. **b**, Surface representation of the STMIC3A tetramer viewed parallel to the membrane (top) and from the cytoplasm (bottom). Adjacent subunits are shown in different shades of blue and CL3 in red. **c**, Top, two neighboring subunits of STMIC3A, with CL3 (red) modelled into its cryo-EM density (mesh). Bottom, enlarged view with the CL3 sequence (residues 371–390). Acidic residues are labelled and shown in red. **d**, Cut-away views of the STMIC3A tetramer colored by electrostatic surface potential (−10 to +10 kT/e; red, negative; blue, positive), shown without CL3 (top) and with CL3 docked in place (bottom). In the top view, the isolated CL3 loop is drawn on the same scale (right), and the arrow marks where it docks into the positively charged lateral conduit. **e**, Top, cryo-EM models of STMIC1, STMIC2, STMIC3A and STMIC4A, showing CL3 density (red mesh) and the net charge of each CL3 loop. Bottom, STMIC phylogeny with heat maps of the net charge of the residues lining the lateral conduit (blue) and of CL3 (purple) for each sequence. Grey boxes mark clades 1, 2, 3/4, 3 and 4. **f**, Top, distributions of CL3 net charge for STMIC1, STMIC2, STMIC3 and STMIC4 sequences and for all other STMICs. Bottom, CL3 charge plotted against lateral-conduit charge for each STMIC sequence. The line is a linear fit and the shading its 95% confidence interval. The two are negatively correlated (R²< 0.25, P = 2.2 × 10⁻¹⁶; phylogenetically independent contrasts). Point shading indicates the number of sequences at each value. The *A. thaliana* paralogs are circled.

Although CL3 is net negatively charged across STMICs, the magnitude of this charge varies among paralogs (**Fig. 4e,f**), with the more recently expanded STMIC3 and STMIC4 clades accumulating additional acidic residues within the loop (**Extended Data Fig. 12d**). Across plant STMICs, variation in CL3 charge is significantly correlated with the electrostatic character of the lateral conduit, with increasingly negative loops associated with increasingly positive conduit surfaces (**Fig. 4f**). STMIC3A resides at one end of this distribution, where strong electrostatic complementarity stabilizes CL3 within the conduit and likely accounts for its well-defined density in the structure. A similar relationship is apparent across the other STMIC structures, with CL3 also relatively well resolved in the highly charged STMIC4A, whereas elongated densities adjacent to the lateral conduits of STMIC1 and STMIC2 suggest that their less negatively charged loops occupy a similar position but might be more weakly or dynamically engaged. Residues within CL3 and the lateral conduit show signatures of evolutionary coupling (**Extended Data Fig. 12f**), consistent with these two regions having co-evolved as a functional module. Together, these observations suggest that evolutionary variation in electrostatic complementarity might tune the stability of the putative CL3 gate across STMIC paralogs.

### pH-dependent remodeling of the STMIC3A permeation pathway

The extensive electrostatic interactions that stabilize CL3 within the lateral conduit raise the possibility that changes in local charge could promote its release. Given that STMICs localize to intracellular membranes (**Fig. 2a**) that can maintain distinct pH gradients in plants^28^, we reasoned that protonation of residues within CL3 or the lateral conduit might weaken their electrostatic complementarity. To explore this possibility, we determined the structure of STMIC3A at pH 5, comparable to the luminal pH of the vacuole in *A. thaliana* cells^29^. Strikingly, we found that CL3 density was no longer apparent, even at thresholds where the surrounding density of the lateral conduit remained well resolved (**Fig. 5a,b; Extended Data Fig. 13a-d**). Acidification thus appears to destabilize the interaction between CL3 and the lateral conduit, potentially relieving the occlusion of the quadrivial ion permeation pathway.

**Fig. 5.**
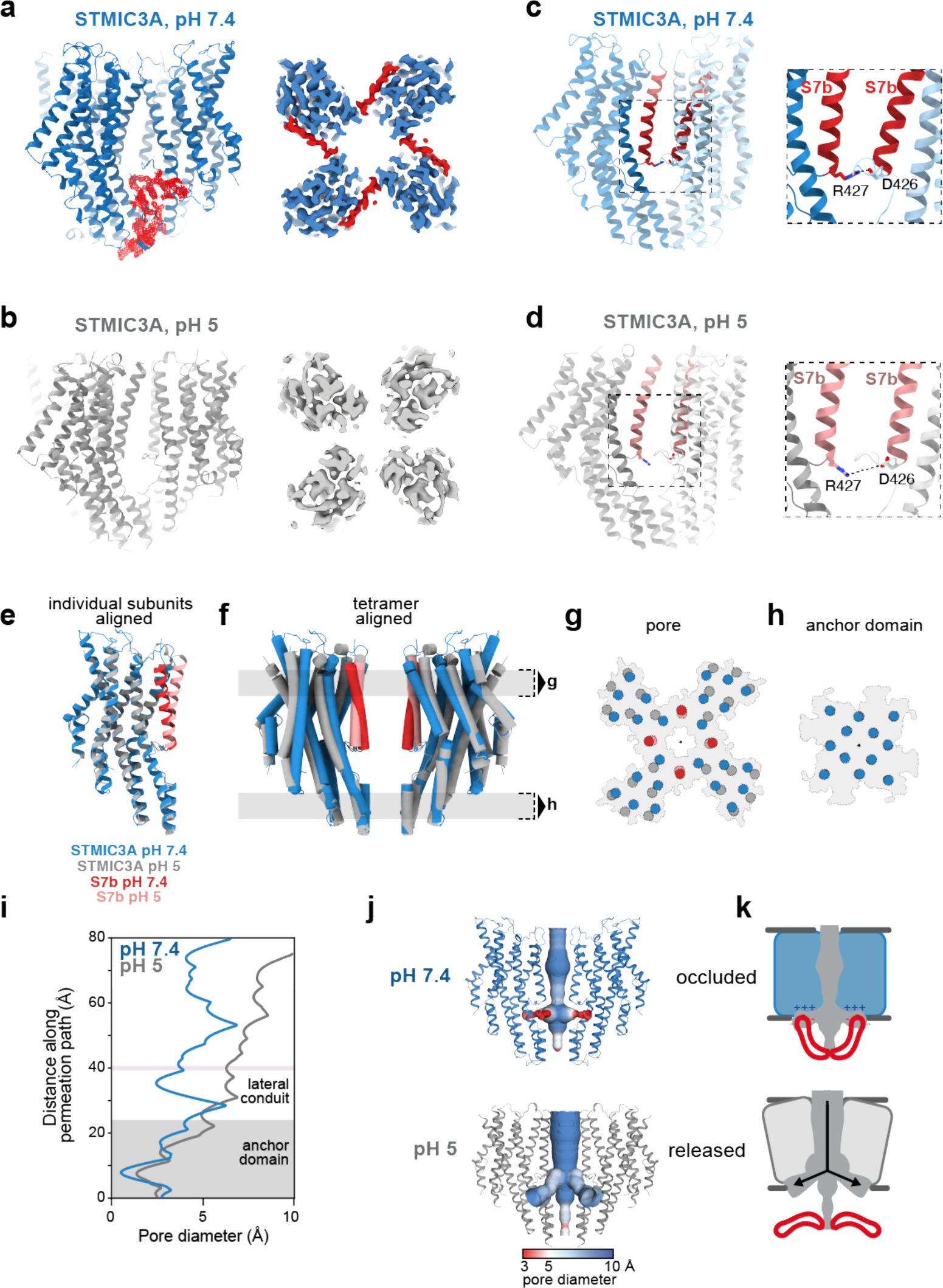
Acidic pH releases CL3 and expands the STMIC3A pore by rigid-body rotation of subunits about the anchor domain. **a, b,** STMIC3A at pH 7.4 (a) and pH 5 (b). Left, side view of the atomic model, with cryo-EM density for CL3 shown in red at pH 7.4. Right, cryo-EM density viewed from the anchor domain side, contoured at 3.0 σ. At pH 7.4, density for CL3 (red) extends across the adjacent subunit to its lateral conduit. At pH 5 it is absent. **c, d,** Neighboring subunits of STMIC3A at pH 7.4 (**c**) and pH 5 (**d**), viewed from the membrane plane to highlight the interface between them. The boxed region is enlarged at right as a thin slab around the interface, with S2 and S5 omitted for clarity. At pH 7.4, R427 at the base of S7b forms a salt bridge with D426 of the adjacent subunit (3.1 Å). At pH 5 the bridge is broken (10.9 Å). The S7bs of neighboring subunits are shown in red (pH 7.4) or light red (pH 5). **e,** A single subunit of STMIC3A at pH 7.4 (blue) superposed on the pH 5 structure (grey) using its own S1–S6 Cα atoms (Cα RMSD 0.9 Å). The transmembrane core superposes as a rigid body, whereas S7b (pH 7.4, red; pH 5, light red) rearranges relative to its own subunit. **f,** Two opposing subunits of STMIC3A at pH 7.4 and pH 5 after superimposing the tetramers via their four anchor domains (Cα RMSD 1.1 Å). Helices are shown as cylinders. The anchor domains coincide, while each subunit core rotates outward by about the anchor. Grey bands mark the layers sectioned in **g** and **h**. **g, h,** Sections through the pore layer (**g**; 47–57 Å above the anchor-domain constriction) and the anchor-domain layer (**h**; 0–10 Å) of the superposed tetramers. Each disc marks where a helix axis crosses the middle of the layer (pH 7.4, blue; pH 5, grey; S7b in red and light red). The light gray background shows the outline of the pH 7.4 section. In the pore layer, the helix positions shift by a mean of 3.6 Å between pH 7.4 and pH 5, while S7b remains close to the pore. In the anchor-domain layer they shift by 0.3 Å. **i,** Pore diameter along the permeation pathway at pH 7.4 (blue) and pH 5 (grey). The grey shading marks the anchor domain, and the pink line marks the level of the lateral conduits. **j,** Permeation pathways of STMIC3A at pH 7.4 (top) and pH 5 (bottom), calculated with HOLE and shown within two opposing subunits. Pore surfaces are colored by radius **k,** Schematic of STMIC3A’s pH-dependent rearrangements. At neutral pH, CL3 engages the positively charged lateral conduit and the subunits adopt a compact arrangement that constricts the pore (occluded). At acidic pH, CL3 is released, the inter-subunit R427–D426 salt bridge is broken, and the subunits rotate outward about the anchor domain, widening the pore and the lateral conduits (released).

Acidification also reorganized the STMIC3A tetramer. Superposition of the anchor domains revealed they were largely unchanged (Cα RMSD 1.1 Å, **Fig. 5f-h**) but that the transmembrane domain of the four subunits pivoted outward through a concerted rigid-body displacement (**Fig. 5g**). The overall architecture of each subunit was largely unchanged, with individual monomers remaining nearly superimposable across pH conditions (Cα RMSD 0.9 Å over S1–S6; **Fig. 5e**). The notable exception was S7b, which tilted (∼18°) and rotated about its own axis (∼30°) relative to the rest of the subunit, pivoting near Thr432. S7b therefore remained close to the pore axis as the surrounding helices splayed outward, widening the entryway of the pore (**Fig. 5i,j**).

The rearrangement of STMIC3A at low pH resembles the quaternary flexibility we observed across STMIC paralogs (**Extended Data Fig. 10c,d; Extended Data Fig. 13g**), in which individual subunits retain their internal architecture while their relative orientations within the tetramer shift. This raises the question of whether a shared structural feature determines whether STMICs adopt a compact or an expanded arrangement. Inspection of the interface between subunits revealed that at the base of S7b, just below the Thr432 pivot, Arg427 forms a salt bridge with Asp426 of the adjacent subunit (3.1 Å; **Fig. 5c**), tethering the helix to its neighbor. Both residues are almost invariant across STMICs from diverse plant lineages (**Extended Data Fig. 13h**), suggesting that this inter-subunit latch is a conserved feature of the family. Notably, the salt bridge is broken in both expanded conformations—STMIC3A at pH 5, in which Arg427 and Asp426 are separated by 10.9 Å (**Fig. 5d**) and STMIC4A at pH 7.4—but is maintained in the more compact arrangements of STMIC1, STMIC2 and STMIC3A at neutral pH (**Extended Data Fig. 13g,i**). These observations suggest that acidification engages an intrinsic conformational flexibility of the tetrameric architecture that may also underlie the structural variation across STMIC paralogs.

Together, the positioning of CL3 within the conduit and its apparent destabilization under acidic conditions suggest a “ball-and-chain”-like gating mechanism, in which a tethered cytoplasmic loop acts as an autoinhibitory plug, reversibly occluding the ion permeation pathway, reminiscent of regulatory mechanisms described in other ion channels^30,31^. Given that CL3 bridges adjacent subunits, its release may also relax constraints on their relative orientations within the tetramer, coupling relief of pore occlusion to expansion of the pore entryway (**Fig. 5j,k**). These structural observations suggest how the conserved 7TMIC scaffold may have been adapted to support distinct modes of channel regulation and physiological function in plants.

## Discussion

Recent advances in protein structure prediction have revolutionized our ability to identify related proteins whose sequence divergence obscures their common ancestry^32^. Insect ORs and GRs offer a striking example. While this vast and divergent family of receptors was initially thought to be an evolutionary innovation of insects, *in silico* analyses revealed that they comprise only a single branch of the 7TMIC superfamily, which is broadly distributed across the tree of life^16–18^. 7TMICs thus provide an exceptional opportunity to examine how evolution has diversified a conserved protein fold for new functions.

Here, we provide the first structural characterization of this family outside insects, focusing on plant homologs to explore how this architecture has evolved under distinct constraints. Whereas ORs and GRs have undergone extensive expansion and diversification across insect species, STMICs comprise only small repertoires with identifiable orthologs across divergent plant lineages, consistent with conserved functions. The insect and plant receptors also appear to operate in distinct cellular contexts. Insect ORs and GRs are expressed almost exclusively in sensory neurons, where they localize to ciliated dendrites and directly detect environmental chemicals^33^. STMICs, by contrast, are found in a diversity of tissues, including cells with no direct exposure to the external environment, and appear to localize predominantly to intracellular membranes. This cellular distribution suggests that, rather than detecting external environmental cues, STMICs are regulated by intracellular signals.

Despite their divergent evolutionary histories and cellular distributions, STMICs largely share the conserved fold and tetrameric architecture of insect chemoreceptors. Nevertheless, several key structural features differ, suggesting alternative modes of gating. Notably, the two sites of conformational flexibility that couple ligand recognition to pore opening in insect chemoreceptors—the ligand-binding pocket and the S7b hydrophobic gate—are stabilized by distinct interactions in STMICs. An extensive polar network links the helices lining the pocket, while S7b rather than packing only against S5 of its own subunit as in insect chemoreceptors^7,9–12,14,15^, contacts with the adjacent subunit and may couple its movements to rigid body rearrangements of the four subunits of the tetramer.

STMICs thus do not appear to rely on the hydrophobic gate of insect chemoreceptors for controlling permeation through the pore. Rather, the elongated intracellular loop, CL3, projects into the lateral conduit, where electrostatic interactions position it to act as a tethered pore blocker. Although this configuration is best resolved in STMIC3A, this blockade appears to be a shared structural feature of STMIC paralogs, suggesting that changes in local charge could regulate access to the permeation pathway.

Such regulation would be well suited to the localization of STMICs on intracellular membranes, including the tonoplast (or vacuolar) membrane, where ion fluxes underlie the changes in guard-cell turgor that drive stomatal movement. Our genetic analyses implicate STMICs in regulating stomatal dynamics, with mutants displaying both enhanced opening in response to red light and reduced closure in response to ABA. The mechanism through which ABA signaling is coupled to channel gating remains to be elucidated, but structural features of STMICs offer clues. Notably, while CL3 of STMIC1 contains fewer acidic residues than STMIC3A, it harbors a known phosphorylation site (Ser377)^34^ within a consensus motif for the ABA-activated kinase OST1. Phosphorylation could increase the negative charge of CL3, rendering it more similar to the acidic loop of STMIC3A and potentially stabilizing its interaction with the lateral conduit. A conceptually similar mechanism has been proposed in SLAC1, a central effector of ABA-induced stomatal closure, in which OST1-dependent phosphorylation of its N-terminus alters electrostatic interactions to shift the gating equilibrium^31,35^. Modulating the charge of autoinhibitory loops may therefore represent a recurring strategy for coupling intracellular ABA signaling to ion homeostasis.

ABA-induced stomatal closure is accompanied by changes in compartmental pH^21,36^, raising the possibility that pH contributes to STMIC regulation. Indeed, at low pH CL3 disengages from the lateral conduit of STMIC3A, consistent with protonation neutralizing the electrostatic interactions that anchor the loop within the pore (**Fig. 5a,b; Extended Data Fig. 13a-d**) and the tetramer shifts to an expanded arrangement resembling that of STMIC4A at neutral pH. STMICs may therefore sample a common conformational landscape, although the conditions favoring each state may vary among paralogs. A distinct mechanism is suggested by STMIC1, whose pore—uniquely among the paralogs—is lined by a ring of histidines that form a narrow constriction (**Extended Data Fig. 9a,d**), reminiscent of the histidine tetrad that serves as both pH sensor and selectivity filter in the influenza A M2 proton channel^37^. STMIC paralogs thus may differ in both their sensitivity and response to pH. Although the structural features of STMICs suggest they function as ion channels, we cannot exclude an alternative function for STMICs, for example in transporting non-ionic solutes or mediating other biochemical processes. Developing functional assays suited to their intracellular localization will be essential to measure ion flux and determine how phosphorylation and changes in cytosolic or luminal pH regulate STMIC activity.

Together, our observations suggest how different structural features of the 7TMIC scaffold serve as substrates for functional diversification. In ORs and GRs, variation in the transmembrane ligand-binding pocket and its allosteric coupling to a conserved gate has allowed these receptors to diversify their selectivity for chemicals in the external environment. In STMICs, by contrast, variation in the charge of CL3 and its coordinated evolution with the electrostatic properties of the lateral conduit suggest a different route to diversification, in which shared pore-blocking mechanisms may instead be tuned to distinct intracellular signals. Exploring the structural diversity of 7TMICs, from prokaryotes to humans, may reveal how this ancient ion channel architecture has been adapted to support diverse signaling requirements and physiological demands. More broadly, studying the 7TMIC family may shed light on principles of how evolution generates functional variations on a common structural theme.

## Acknowledgements

We thank J. Butterwick, S.R. Datta, C. Fankhauser, E. Farmer, J. Hollis, S. Murthy, N. Paknejad, J. Santiago and members of the Benton and Ruta labs for discussions and comments on the manuscript. M. Ebrahim, J. Sotiris, and H. Ng at The Rockefeller University Evelyn Gruss Lipper Cryo-Electron Microscopy Resource Center provided valuable technical support. N.J.H. was supported by a Human Frontier Science Program Long-Term Fellowship (LT-0003/2022L) and by the New Jersey Institute of Technology. Research in R.B.’s laboratory was supported by the University of Lausanne, an ERC Advanced Grant (833548), and the Swiss National Science Foundation (310030B-185377 and 3200-0-239882). T.G.A. is funded by the Max Planck Society and the Alexander von Humboldt Foundation’s Sofja Kovalevskaya program. V.R. is a Howard Hughes Medical Institute Investigator.

## Author Contributions

X.F. designed and performed the structural analyses of STMICs, with help from B.G. N.J.H. conceived and performed the phylogenetic, evolutionary coupling and transcriptomic analyses. T.G.A. conceived and designed the plant experiments, and R.C. and T.G.A. performed them, with help from D.G. and L.E. R.B., T.G.A. and V.R. conceived and supervised the project and wrote the manuscript with input from all authors.

## Competing Interests

The authors declare no competing interests.

## Data Availability

The reconstructed cryo-EM density maps in this study have been deposited in the Electron Microscopy Data Bank (EMDB) with the corresponding atomic models deposited in the Protein Data Bank (PDB). These will be available upon publication.

## Methods

### Homolog identification, phylogenetics and ancestral sequence reconstruction

A plant STMIC sequence database was assembled by performing an exhaustive PSI-BLAST search of the NCBI nr database using NP_001328064 (*Arabidopsis thaliana*) as the query (e-value cutoff 1E-10). To reduce sequence redundancy, CD-HIT was used to cluster the sequence database by 90% sequence identity, keeping the longest cluster representative for subsequent analysis. To validate the sequence database, DeepTMHMM^38^ was used to predict transmembrane topology; sequences with fewer than 6 or more than 8 predicted transmembrane segments were discarded. 6 was allowed as DeepTMHMM often fails to predict the split in S7a/S7b; 8 was allowed as DeepTMHMM sometimes predicts a hydrophobic helical region as a transmembrane segment or occasionally splits a TM segment into 2 predicted regions with short gaps between them^17^). Paralog counts **Fig. 1c** were extracted from EnsemblPlant; Chlorophyte and *Klebsormidium* homologs were manually counted. The taxonomic color scheme in **Fig. 1b** and **Fig**. **1c** match, but the exact species included do not – **Fig**. **1b** only relies on a subset of representative well-annotated genomes, while **Fig**. **1c** uses sequences from the entire database.

For rooting, 7TMIC sequences from *Vitrella brassicaformis*, *Micromonas pusilla*, *Chloropicon primus*, *Chlamydomonas reinhardtii*, *Volvox carteri*, and *Gonium pectorale* were selected as possible outgroups (all identified in previous screens^16–18^; **Extended Data Fig. 1a**). These homologs share ∼10% amino acid sequence identity with *A. thaliana* STMICs. To identify the best possible outgroup(s), we assessed the ability of BLASTP to detect sequence similarity between the putative outgroups and STMICs. The sequence database and these putative outgroups were clustered using the CLANS web server (e-value threshold 0.01) and visualized in sequence space in Cytoscape, via the Prefuse Force Directed Layout (**Extended Data Fig. 1b**). The 7TMICs from *M. pusilla* and *C. primus* were densely connected to streptophyte STMICs and were thus selected as the outgroups.

Muscle5 was used to generate an ensemble of 16 alignment permutations (using the super5 algorithm). This produced extremely gap-rich alignments averaging 15,888 columns (**Table S3**). We then used trimal (using the -gappyout option) to remove these gap-rich columns from the alignment ensemble, resulting in MSAsaveraging 447 columns, which was close to the average sequence length in the STMIC database (471 amino acids). We next assessed the consistency of the phylogenetic information contained in these alignments by generating a forest of phylogenetic trees via FastTree2, using the LG, JTT, and WAG substitution models, and the -gamma option. The 48 trees in this phylogenetic forest were then rooted with the chlorophyte sequences and visualized in multidimensional tree space using the R packages phytools and treespace (**Extended Data Fig. 1c**). RogueNaRok was then used to identify and remove rogue taxa (sequences greatly contributing to differences between the alignments/trees; **Table S4**). The resulting consensus tree (**Extended Data Fig. 1d**) was overwhelmingly resolved (having 895 of 967 possible bifurcations), strongly indicating that, despite being at the border of the twilight zone, STMICs can be confidently aligned and phylogenies can be confidently inferred.

For the final analysis, the sequence database *sans* rogues was realigned using Muscle5 (using the super5 algorithm and default settings) and gap-rich columns were removed using trimal (using the -gappyout option). IQ-Tree (v2.2.2.6) was then used to generate a maximum likelihood phylogenetic tree (**Extended Data Fig. 2b**, top left). ModelFinder^39^ was used to pick the substitution model (JTT+F+R9) under the Bayesian information criterion. Branch support was measured by ultrafast bootstrapping (UFBoot2) and the Shimodaira–Hasegawa aLRT test (both with 1,000 iterations). A parallel Bayesian tree (**Extended Data Fig. 2b**, top right) was also generated via MrBayes using default settings and the JTT substitution model; Markov chain Monte Carlo analyses were run until convergence (average standard deviation of split frequencies < 0.05), with 25% burn-in. The resulting phylogenetic trees were then rectified and rearranged in a species-aware way using NOTUNG (**Extended Data Fig. 2b**, bottom), against a species tree from the NCBI Common Tree (with polytomies randomly resolved using the ape multi2di function). Poorly supported branches (UFBoot or Bayesian posterior probability < 0.95) were candidates for rearrangement under the assumption that incorrect placement was more likely than gene duplications (duplication weight 1.5).

The representative tree in **Fig. 1b** was generated by first calculating the strict consensus of the species-aware ML and Bayesian trees. Polytomies (i.e. disagreements) were then resolved using the same species-aware approach. Finally, IQ-Tree was used to estimate branch lengths using the original MSA and the JTT+F+R9 substitution model. Branch support was calculated using the aBayes tests.

Ancestral sequence reconstructions were performed on the final tree in IQ-Tree using the JTT+F+R9 model. Gap probabilities were calculated using MSAs constituted by a single character for all amino acids and a single character for gaps, and ancestral node states were calculated using a model that favored neither.

Trees were visualized and formatted using iTOL and Affinity Designer 2.

### Sequence analyses

Consensus sequences and column occupancies were generated in Jalview. Sequence logos were generated using JalView and the WebLogo server. Sequence alignments were visualized and formatted using JalView and Affinity Designer 2.

CL3 (S6-S7) lengths were calculated from the full MSA of the STMICs, and a second MSA of all *D. melanogaster* ORs and GRs; loops were defined as all of the amino acids between S6 and S7 of *A. thaliana* STMIC3A and *D. melanogaster* Orco, as predicted by DeepTMHMM. Loop charge was calculated by assigning +1 charge to positively charged amino acids and -1 charge to negatively charged amino acids, and then summing the scores. Pairs of co-evolving amino acids were identified by CAPS v2.0. Co-evolution analysis was performed on the entire STMIC clade and on sub-clades. Pairs, clusters of pairs, clusters of overlapping pairs (visualized in the figures), Pearson’s correlations, and bootstrap values are in the supplemental files.

Membrane localization predictions were performed using the DeepLoc2.1 webserver^40^. DeepLoc2.1 probability thresholds are as follows: plasma membrane, 0.5646; endoplasmic reticulum, 0.609; lysosome/vacuole, 0.5848; Golgi apparatus, 0.6494; nucleus, 0.5014; plastid, 0.6395; mitochondrion, 0.622; and peroxisome, 0.7364.

### Plant material and growth conditions

*A. thaliana* ecotype Columbia-0 (Col-0) was used in all experiments. Seeds were surface-sterilized with chlorine gas for 3 hours ^41^, sown on agar plates containing half strength Murashige and Skoog media (½ MS; 2.45 g/L MS salts including vitamins, 10 mM 2-(N-morpholino)ethansulfonic acid (MES) (Duchefa), 0.8% plant agar (Duchefa), pH adjusted to 5.8 with KOH). Seeds were stratified in the dark at 4°C for 2 days. Plates were then placed vertically in a growth chamber under a 16 h light/8 h dark cycle at 21 °C/19 °C. For the controlled growth assays, seeds were germinated on potting soil; genotype distribution was randomized among trays. For the first 2 weeks, all plants received tap water. For the following 2 weeks, plants received tap water (mock) or 150 mM NaCl solution, or water was withheld (“drought”). Rosette fresh weight was measured after 4 weeks of growth under a 16 h light/8 h dark cycle at 21°C.

### Generation of transgenic reporter lines

For generation of transcriptional reporter lines, the predicted promoter region of the six *A. thaliana STMIC* genes were cloned in a pUC19 vector using In-Fusion cloning following the manufacturer protocol (Takara Bio) (**Table S5**). Three copies of nuclear-localized mVenus (NLS3mVenus) were cloned in pDONR221 vector via Gateway BP-clonase II reaction, according to the manufacturer instructions (Thermo Fisher Scientific). pDONR221 and pUC19 vectors were assembled in the destination vector pED97 via LR-clonase II reaction (Thermo Fisher Scientific).

To generate protein fusion reporters, we cloned the genomic region of each gene of interest in frame downstream of the mCitrine coding sequence in pDONR221 using Gateway BP Clonase II (Thermo Fisher Scientific) (**Table S5**). We then assembled the inserts from pDONR221 and pUC19 in the destination vector pED97 using Gateway LR Clonase II (Thermo Fisher Scientific).

Transformation was performed following an improved floral dipping method ^42,43^. Plasmids of interest were transformed in *Agrobacterium tumefaciens* (strain GV3101) via heat-shock method^44^. Plasmid DNA (100-1000 ng) was added to thawed GV3101 cells, tubes were kept on ice for 15 min and transferred to liquid nitrogen for 5 min. Tubes were then incubated at 37°C for 5 min. The obtained cell suspension was added to 1 ml liquid lysogeny broth medium (LB; tryptone 10 g/l, yeast extract 5 g/l, NaCl 10 g/l, pH 7.0) in a 15 ml Falcon tube and incubated at 28°C for 1 h. Cells were spun down, supernatant discarded, pellet resuspended in liquid LB and plated on yeast extract beef plates (YEB; beef extract 5 g/l, yeast extract 1 g/l, peptone 5 g/l, sucrose 5 g/l MgSO_4_ 300 mg/l, 20 g/l Agar, pH 7.2) containing the appropriate antibiotics (GV3101 is gentamycin and rifampicin resistant and respective plasmid resistance). Plates were incubated for 48 h at 28°C. Single colonies were picked from the plates, resuspended in 10 μl H_2_O, plated as a lawn on YEB plates containing antibiotics and incubated for 2-3 days at 28°C. Healthy, flowering A. thaliana plants (4–5 weeks old) were used for floral dipping. The densely grown A. tumefaciens cells were collected from the YEB plates and resuspended in 30 ml liquid YEB. The cells were added to a 5% sucrose solution containing 0.03% Silwet L-77. The inflorescences were briefly dipped in the *A. tumefaciens* solution and kept covered and in the dark overnight before being transferred back to the greenhouse chamber to set seeds.

### Confocal imaging of reporter lines

For transcriptional reporters, 7-day-old seedlings stably expressing the reporter were fixed for 1 h in 4% paraformaldehyde in 1× phosphate-buffered saline (PBS), pH 6.9. Seedlings were washed three times 2 h in 1x PBS solution. Seedlings were then cleared in ClearSee solution for 2-3 days following a standard ClearSee-based protocol (xylitol 10% (w/v), sodium deoxycholate 15% (w/v), urea 25% (w/v) in water) ^45^. Samples were stored in ClearSee and stained with Calcofluor White prior imaging (0.1% Calcofluor White in ClearSee)^46^. Seedlings were imaged using a Plan-Apochromat 40×/1.3 Oil DIC (UV) VIS-IR M27 objective. Excitation and emission wavelengths were 514 nm and 520–565 nm for mVenus and 405 nm and 410–450 nm for Calcofluor White, respectively. For the protein fusion reporters, 7-day-old seedlings stably expressing the reporter were grown on ½ MS were directly mounted in water on a glass slide and imaging was performed on a Zeiss LSM980 confocal microscope using Plan-Apochromat 63x/1.40 Oil DIC M27 objective. Chloroplast autofluorescence was imaged with λEx = 508, λEm = 650-690 nm and mCitrine with λEx = 514 nm, λEm = 520-565 nm.

### Generation of *stmic* mutants

T-DNA insertion lines were obtained from the Nottingham *Arabidopsis* Stock Center (NASC). STMIC1: SALK_045837C; STMIC2: SALK_041806C; STMIC3A: SALK_017487C; STMIC3B SALK_060244; STMIC4A: SALK_024961C, STMIC4B: SALK_025439C. The location of the T-DNA insertion were determined using the SIGnAL (Salk Institute Genomic Analysis Laboratory) website.

CRISPR/Cas9 *STMIC* mutants: we used the protocol described by^47^. Briefly, two guide RNAs (gRNA) per genes of interest were designed using the CHOPCHOP web tool^48^ and appropriate overhangs were added to the oligonucleotides according to protocol, namely 5’-ATTG-3’ and 5’-AAAC-3’ (**Table S6**). The complement oligonucleotides were hybridized and resulting gRNAs were cloned in the shuttle vectors via GoldenGate cloning (**Table S6**). The shuttle vectors were further cloned in the recipient vector via GoldenGate reaction. The resulting plasmid was transformed in *A. tumefaciens* (strain GV3101) for subsequent *A. thaliana* transformation. Transformants were selected using FastRed seed coat fluorescent marker^49^

### Stomatal aperture assay

Stomatal aperture assays were performed using protocols adapted from ^50–53^. Briefly, abaxial epidermal peels were obtained from rosette leaves of five-week-old *A. thaliana* plants using adhesive tape. Peels were pre-incubated for 4 h in assay buffer containing 5 mM KCl, 10 mM MES and 50 µM CaCl₂, adjusted to pH 6.15 with KOH. For light-induced stomatal opening assays, epidermal peels were kept in darkness and illuminated with red light alone for 2 h and then exposed to combined red and blue light for a further 2h. Peels remained in assay buffer throughout the experiment. For ABA-induced stomatal closure assays, epidermal peels were treated with 10 µM abscisic acid (ABA) for 2 h in darkness alongside mock-treated controls. Epidermal peels were imaged using a Zeiss Axio Zoom.V16 microscope, and stomatal apertures were quantified from the resulting images.

### Structural methods

#### Cell culture and recombinant expression of STMICs

FreeStyle 293-F cells (Gibco) were cultured in SMM 293T-II medium (Sino Biological Inc.) at 37 °C with 8% CO₂. Codon-optimized DNA sequences encoding full-length AtSTMICs were synthesized (GenScript) and cloned into pCAG expression vectors containing an N-terminal FLAG–Twin-Strep–mVenus-3C tag. All constructs were verified by DNA sequencing following plasmid preparation (mini-prep or maxi-prep) before transfection.

Cells were transiently transfected with the corresponding expression plasmids using linear polyethylenimine (PEI MAX, MW 40,000) at a cell density of 1.5-2.0 × 10⁶ cells/ml. For each liter of cell culture, 1 mg of plasmid DNA and 3 mg of PEI MAX were mixed in 40 ml of culture medium and incubated for 15 min before being added to the cells. Cells were harvested 48 h after transfection for subsequent protein validation and purification.

#### Protein validation and purification

Harvested cell pellets were resuspended in lysis buffer containing 25 mM HEPES (pH 7.4) and 150 mM NaCl. For initial assessment of protein expression and biochemical behavior, cell pellets corresponding to 5 ml of culture were resuspended in 500 μl of extraction buffer containing 25 mM HEPES (pH 7.4), 150 mM NaCl, 1% (w/v) glyco-diosgenin (GDN), and 3× protease inhibitor cocktail (Selleck). The samples were incubated with gentle rotation at 4 °C for 2 h to solubilize target proteins. The resulting supernatant after 30 min, 12,000x g centrifugation were filtered through a 0.22-μm Spin-X centrifugal filter to remove insoluble material and aggregates. Subsequently, 100 μl of the clarified extract was loaded onto a Superose 6 Increase column for fluorescence-detection size-exclusion chromatography (FSEC) analysis to assess protein expression, homogeneity, and oligomeric behavior.

Large-scale protein purification was performed using 2-5 l of cell culture, depending on the protein expression levels estimated from FSEC analysis. Harvested cell pellets were resuspended in extraction buffer containing 25 mM HEPES (pH 7.4), 150 mM NaCl, 1% (w/v) glyco-diosgenin (GDN), and 3× protease inhibitor cocktail (Selleck), followed by incubation with gentle rotation at 4 °C for 2 h. The lysates were then clarified by centrifugation at 16,000 g for 1 h at 4 °C. The resulting supernatants were incubated with Strep-Tactin affinity resin for 2 h at 4 °C with gentle rotation. The resin was subsequently washed three times with wash buffer containing 25 mM HEPES (pH 7.4), 150 mM NaCl, 0.04% (w/v) GDN, and 1× protease inhibitor cocktail (Selleck). Bound proteins were eluted using elution buffer containing 25 mM HEPES (pH 7.4), 150 mM NaCl, 0.02% (w/v) GDN, and 1 mg/ml desthiobiotin. The eluate was collected and incubated with in-house purified 3C protease to remove the N-terminal affinity tag. Following proteolytic cleavage, the sample was concentrated and subjected to size-exclusion chromatography using a Superose 6 Increase column. Peak fractions containing the target protein were pooled and concentrated to approximately 8 to 10 mg/ml for cryo-EM sample preparation.

#### Cryo-EM sample preparation and data acquisition

UltraAuFoil grids (R1.2/1.3, Quantifoil) were freshly glow-discharged in air before use. Freshly purified protein samples were applied to the grids in Vitrobot (Thermo Fisher Scientific) chamber (10 °C, 100% humidity). After blotting for 4 s, the grids were plunge-frozen in liquid ethane and subsequently stored in liquid nitrogen for cryo-EM screening and data collection.

Cryo-EM images were collected on a 300 kv Titan Krios transmission electron microscope (Thermo Fisher Scientific) equipped with a Gatan K3 direct electron detector and a GIF Quantum energy filter. Movies were acquired at a pixel size of 0.86 Å with a nominal defocus range of -0.8 to -1.5 μm. Movie stacks were recorded in TIFF format using SerialEM in multishot acquisition mode, with a total electron dose of approximately 50 e^-^Å^-2^ per movie.

#### Cryo-EM data processing

All STMIC datasets were processed using similar workflows owing to their structural homology and comparable biochemical behavior. Raw movies were preprocessed in cryoSPARC Live during data acquisition, followed by subsequent image processing and three-dimensional reconstruction in cryoSPARC.

Taking the STMIC3A dataset as an example, a total of 5,752 super-resolution movies were collected and subjected to real-time motion correction and contrast transfer function (CTF) estimation in cryoSPARC Live. The curated exposures from cryoSPARC Live session were exported to cryoSPARC for further processing. Initial particles were identified by blob picking from 50 representative micrographs and subjected to 2D classification to generate templates for template-based particle picking. This procedure yielded 1,609,742 particles, which were extracted with twofold binning (bin-2) and subjected to 2D classification. A total of 1,368,281 particles from classes displaying recognizable membrane protein features were retained. A subset of particles from the best-resolved 2D classes, exhibiting well-defined secondary structural features, was selected for *ab-initio* reconstruction to generate initial 3D references. A reconstruction displaying clear structural features was selected as the reference for subsequent heterogeneous refinement, together with a decoy reference representing junk particles. Multiple rounds of heterogeneous refinement were performed using the particles retained from 2D classification, yielding 706,120 particles assigned to the target correct class. These particles were subjected to an additional round of 2D classification, and subset particles from the best-resolved classes were selected to train a Topaz particle-picking model. The trained Topaz model was subsequently applied to the dataset, providing 4,471,309 particles, which were extracted and subjected to multiple rounds of heterogeneous refinement using one target reference and two decoy references. A final subset of 474,777 particles was selected for non-uniform refinement with imposed C4 symmetry, resulting in a reconstruction at 2.9 Å resolution. To further improve the reconstruction, the selected particles were exported to RELION for Bayesian polishing and subsequently re-imported into cryoSPARC for further refinement. The polished particles were subjected to iterative global CTF refinement to correct for exposure-group-dependent aberrations from data collection, with non-uniform refinement performed between successive rounds to evaluate reconstruction quality. The final global CTF-refined particle set yielded a reconstruction at 2.3 Å resolution with C4 symmetry.

#### Model building and refinement

Initial atomic models for each STMIC were built de novo using ModelAngelo ^54^ from corresponding cryo-EM density maps and protein sequences. The resulting models were manually inspected and adjusted in Coot to correct errors and build missing residues to improve the fit to the map. Real-space refinement against the corresponding cryo-EM maps was then performed using PHENIX. Further model optimization was carried out in ISOLDE, followed by a final round of real-space refinement in PHENIX.

#### Structural analysis

Structures were compared in ChimeraX^55^ and with custom Python scripts. For comparisons between paralogs, Cα atoms of STMIC1, STMIC2 and STMIC4A were paired with those of STMIC3A by sequence alignment. Core pairs were selected by iterative pruning (2.0 Å cutoff) after superposition of single subunits. RMSDs were then calculated over these residues after superposition of either single subunits or whole tetramers, and are also reported for all structurally equivalent Cα pairs (∼300 per subunit). For comparison of STMIC3A at pH 7.4 and pH 5, the structures were superposed on the anchor domains (residues 143, 228–254, 327–341 and 401–414). Subunit displacements were described as rigid-body rotations relative to the pore axis, defined as the normal to the plane of the subunit centroids. The tilt and rotation of S7b (residues 427–450) were measured after superposition of S1–S6 of each subunit. Ligand-binding pocket volumes were calculated with Fpocket^56^ with default settings and permeation pathways with HOLE using simple AMBER vdw radii.

#### Statistical analyses

Phylogenetically Independent Contrasts (PICs) of protein domain charges were performed using the R package phytools; data were transformed using the pic function and then regressed using the lm function. Co-evolving amino acids were identified by calculating Pearson’s correlation coefficients (keeping correlations where p<0.001). Graphics were generated and formatted using R and Affinity Designer 2. Rosette fresh weight was compared between wild type and stmic-6X #1 separately within the mock, salt and drought conditions using two-sided Welch’s t-tests, without correction for multiple comparisons. One missing fresh-weight measurement was omitted without imputation.

Claude (Anthropic) was used to assist with code, plotting, and data-consistency checks, all of which were reviewed and verified by the authors.

---

**Extended Data Fig. 1.**
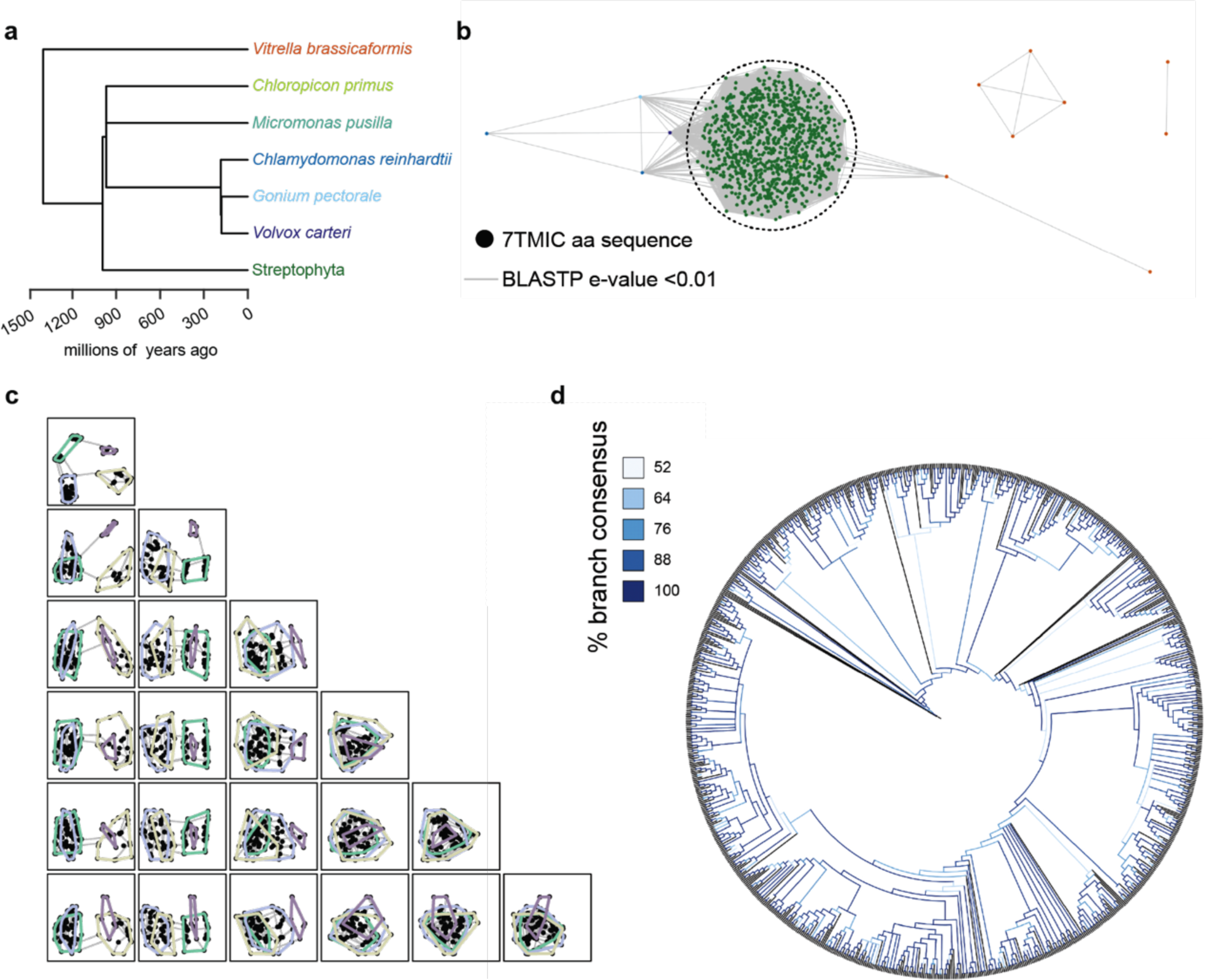
Outgroup selection and robustness of the STMIC phylogeny. **a**, Species tree of the organisms whose 7TMICs were considered as outgroups for rooting the STMIC phylogeny: *Vitrella brassicaformis*, *Chloropicon primus*, *Micromonas pusilla*, *Chlamydomonas reinhardtii*, *Gonium pectorale* and *Volvox carteri*, with Streptophyta. Divergence times from TimeTree ^58^. Colors match **b**. **b**, Sequence-similarity network of the STMIC database and the candidate outgroup 7TMICs, generated with CLANS and laid out in Cytoscape (Prefuse force-directed layout). Each node is one 7TMIC sequence. Edges connect pairs with a BLASTP E-value < 0.01. Streptophyte STMICs form a single dense cluster (dashed circle). The *M. pusilla* and *C. primus* 7TMICs connect densely to this cluster and were chosen as outgroups. The *V. brassicaformis* and volvocine homologs are poorly connected or disconnected and were excluded. **c**, Consistency of phylogenetic signal across alignments and substitution models. Sixteen alternative alignments were generated with Muscle5 (super5) and trimmed with trimAl (-gappyout). Trees were inferred from each with FastTree2 under the LG, JTT and WAG models (+Γ), giving 48 trees. These are shown in tree space (multidimensional scaling of pairwise tree distances, phytools/treespace). Each panel plots one pair of the first seven axes. Outlines enclose putative treespace clusters of topologically similar trees, only clearly discernible in the first dimension (top-left). **d**, Consensus of the 48 trees after removal of rogue taxa identified with RogueNaRok. Branches are colored by the percentage of trees that support them. 895 of 967 possible bifurcations are resolved.

**Extended Data Fig. 2.**
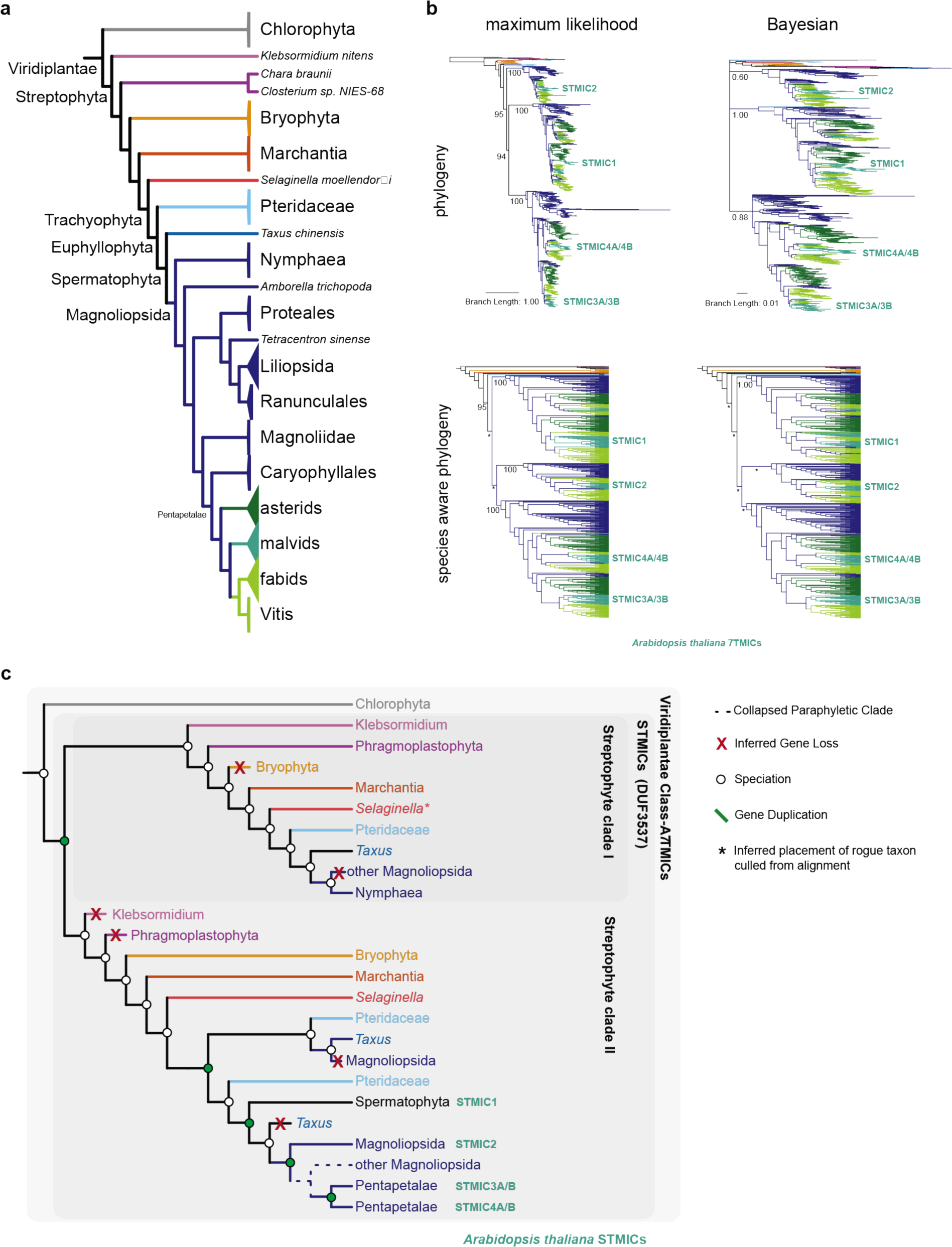
Phylogeny and evolutionary history of plant STMICs. **a**, Species tree of the Viridiplantae taxa represented in the STMIC phylogeny, from the NCBI Common Tree. Branch colors denote taxonomic groups and are used in **b** and **c**, and in Fig. 1b and 1c. Please note that in these, and all trees, “Bryophyte” refers only to *Sphagnum*, *Ceratodon*, and *Physcomitrium*, in accordance with the NCBI common tree. The paraphyletic placement of Marchantia is due to the random resolution of the polytomies between these Bryophytes in the NCBI common tree and other databases (as the species aware method cannot support polytomies, and all polytomies were resolved randomly - see methods). Recent work has shown that Bryophytes, including Marchantia, are monophyletic^59^. Accordingly, in the final tree, the paraphyly of Bryophyta is poorly supported (Fig. 1b). Beyond its poor support, the monophyly/paraphyly of Bryophytes has no impact on the conclusions of this analysis, so we did not take any special effort to “correct” this singular branch on the final trees. **b**, STMIC gene trees inferred by maximum likelihood (left; IQ-TREE, JTT+F+R9 model) and Bayesian inference (right; MrBayes, JTT model). Top, unrooted inference. Bottom, the same trees after species-aware rearrangement with NOTUNG against the species tree in **a**. Branches with UFBoot support < 95% or posterior probability < 0.95 were treated as candidates for rearrangement, with a duplication weight of 1.5. Branches are colored by taxonomy as in **a**; the clades containing the *A. thaliana* STMICs are labeled. **c**, Summary of STMIC evolution reconciled with the species tree, derived from the strict consensus of the species-aware maximum-likelihood and Bayesian trees, emphasizing the evolutionary history of *A. thaliana* STMICs.

**Extended Data Fig. 3.**
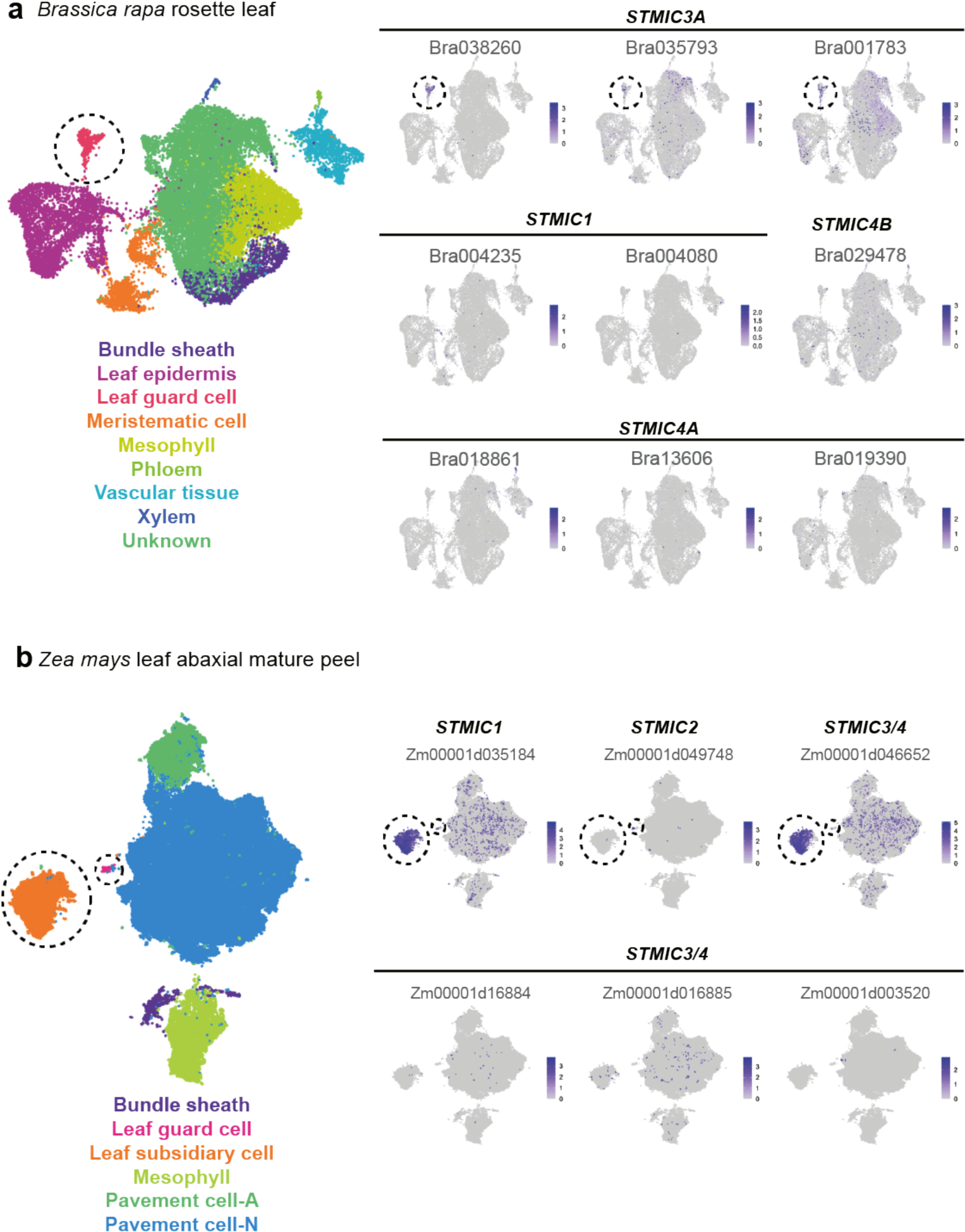
STMIC homologs are expressed in the stomatal complexes of Brassica rapa and maize. **a**, *STMIC* expression in *Brassica rapa* rosette leaves (precomputed UMAPs from CRA006988 ^60^). Left: UMAP with color-coded cell types, with guard cells circled. Right: UMAPs showing expression for each STMIC. Color scales show relative expression for each STMIC (extracted directly from the data as retrieved from scPlantDB). All three STMIC3A homologs are expressed in guard cells, but only Bra038260 is a significant guard-cell marker as determined by the Seurat FindAllMarkers function, as utilized by the scPlantDB analysis pipeline. Bra018861 (*STMIC4A*) is a significant marker of phloem. **b**, *STMIC* expression in *Zea mays* leaf abaxial mature peels (precomputed UMAPs from SRP325657, ^61^). Left: UMAP with color-coded cell types, with guard cells and subsidiary cells circled. Right: UMAPs of expression for each *STMIC*, where scale bars show relative expression for each STMIC (extracted directly from the data as retrieved from scPlantDB). *STMIC1* and a *STMIC3/4* homolog (Zm00001d046652) are significant markers of leaf subsidiary cells. *STMIC2* is a significant marker of guard cells.

**Extended Data Fig. 4.**
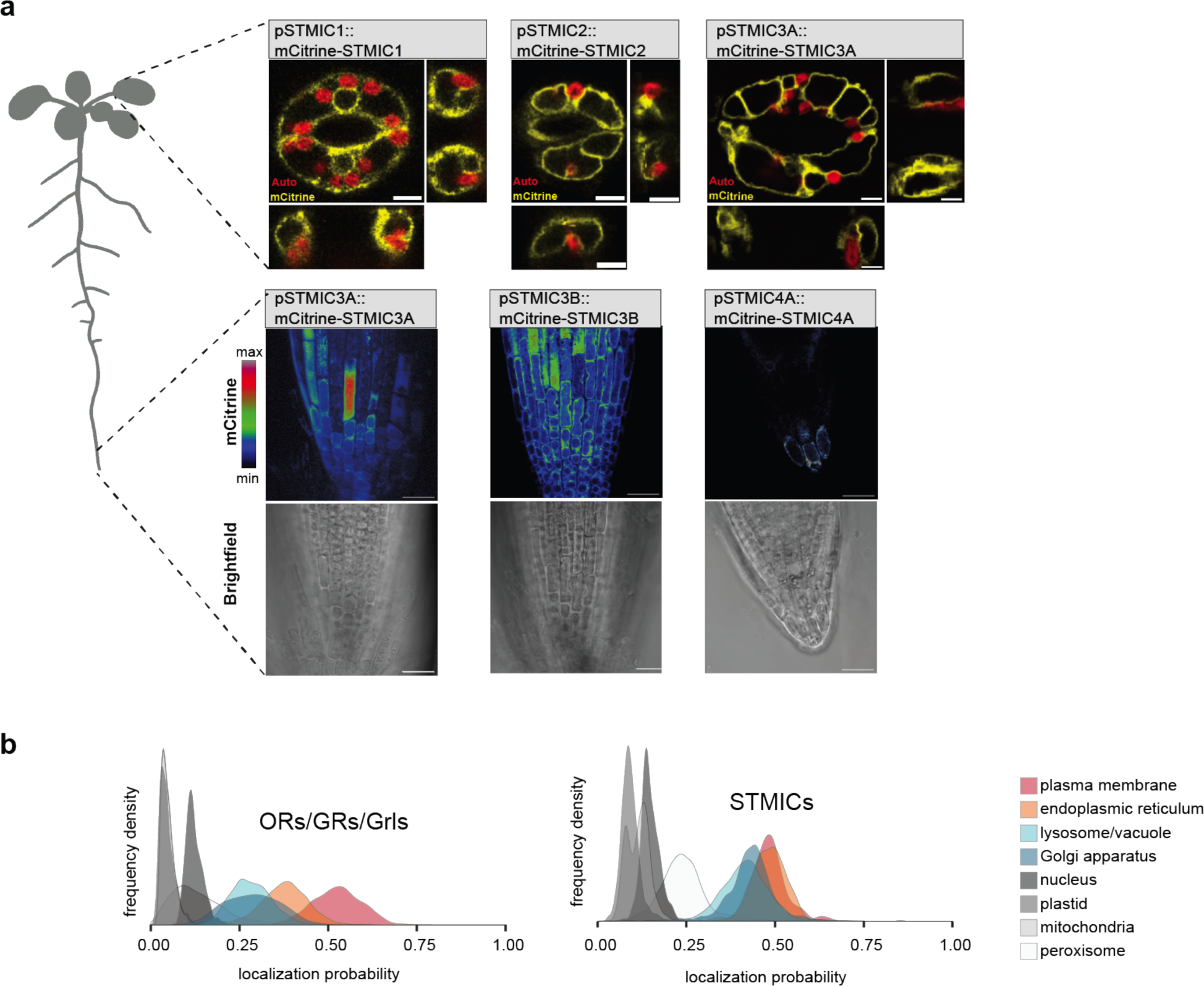
Subcellular localization of STMICs. **a**, Confocal images of 7-day-old *A. thaliana* seedlings expressing N-terminal mCitrine fusions of STMICs under their native promoters. Top, guard cells expressing mCitrine–STMIC1, mCitrine–STMIC2 and mCitrine–STMIC3A (yellow, mCitrine; red, chloroplast autofluorescence), with orthogonal views to the right and below each image. Bottom, root tips expressing mCitrine–STMIC3A, mCitrine–STMIC3B and mCitrine–STMIC4A, with mCitrine intensity shown in a pseudocolor scale (min–max), and the corresponding bright-field images. Images were acquired on a Zeiss LSM980 with a 63×/1.40 oil objective: mCitrine excited at 514 nm, emission 520–565 nm; chlorophyll excited at 508 nm, emission 650–690 nm. Scale bars, 5 µm (guard cells) and 25 µm (roots). **b**, Predicted subcellular localization of 1,601 insect ORs and GRs as well as animal GR-like(GRL) proteins^62^ (left) and 946 plant STMICs (right), shown as frequency distributions of DeepLoc 2.1 localization probabilities for each compartment^63^. The insect and animal receptors are predicted mainly at the plasma membrane. STMIC predictions are spread across the plasma membrane, endoplasmic reticulum, Golgi apparatus and lysosome/vacuole, consistent with localization to internal membranes.

**Extended Data Fig. 5.**
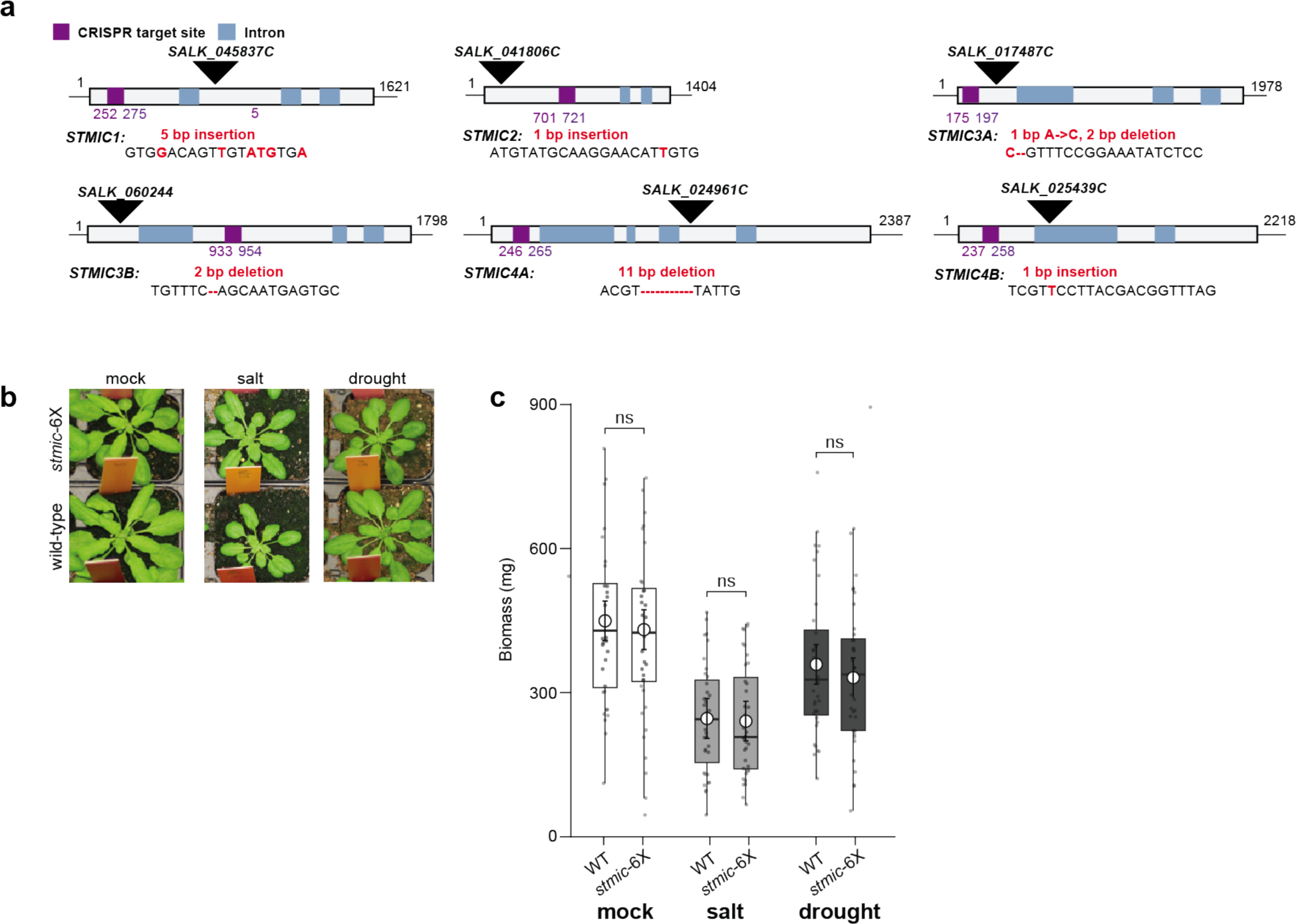
A *stmic* sextuple mutant grows similarly to wildtype under standard, salt and drought conditions. **a**, Gene models of the six *A. thaliana* STMIC genes, showing the mutant alleles used in this study. Boxes are the genomic sequence, numbered from the start codon (+1) to the stop codon. Light blue segments are introns. Black triangles mark the T-DNA insertion sites of the SALK lines: STMIC1, SALK_045837C; STMIC2, SALK_041806C; STMIC3A, SALK_017487C; STMIC3B, SALK_060244; STMIC4A, SALK_024961C; STMIC4B, SALK_025439C. Purple boxes mark the CRISPR–Cas9 target sites, numbered by position. The sequence of each CRISPR allele is shown below its gene model, with the mutation in red: STMIC1, 5-bp insertion; STMIC2, 1-bp insertion; STMIC3A, A→C substitution and 2-bp deletion; STMIC3B, 2-bp deletion; STMIC4A, 11-bp deletion; STMIC4B, 1-bp insertion. Inserted bases are shown in red and deleted bases as dashes. Single mutants carry the T-DNA alleles. stmic-6X line 1 combines the STMIC1 and STMIC2 T-DNA alleles with CRISPR alleles of the other four genes, and line 2 carries CRISPR alleles of all six genes. **b**, Representative wild-type (Col-0) and *stmic* sextuple mutant (*stmic-6X* #1) plants after 4 weeks of growth under mock, NaCl or drought conditions. **c**, Rosette fresh weight of wild-type and *stmic-6X* #1 plants under mock, salt (150 mM NaCl) or drought conditions. Boxes show the median and interquartile range; whiskers extend to the most extreme observations within 1.5 times the interquartile range of the lower and upper quartiles. Grey dots represent individual plants, and white circles and error bars indicate the mean ± s.e.m. n = 36 plants per genotype and condition, except for wild type under salt treatment (n = 35). Wild type and *stmic-6X* were compared within each condition using two-sided Welch’s *t*-tests, without correction for multiple comparisons; ns, not significant (*P* = 0.66, mock; *P* = 0.83, salt; *P* = 0.44, drought).

**Extended Data Fig. 6.**
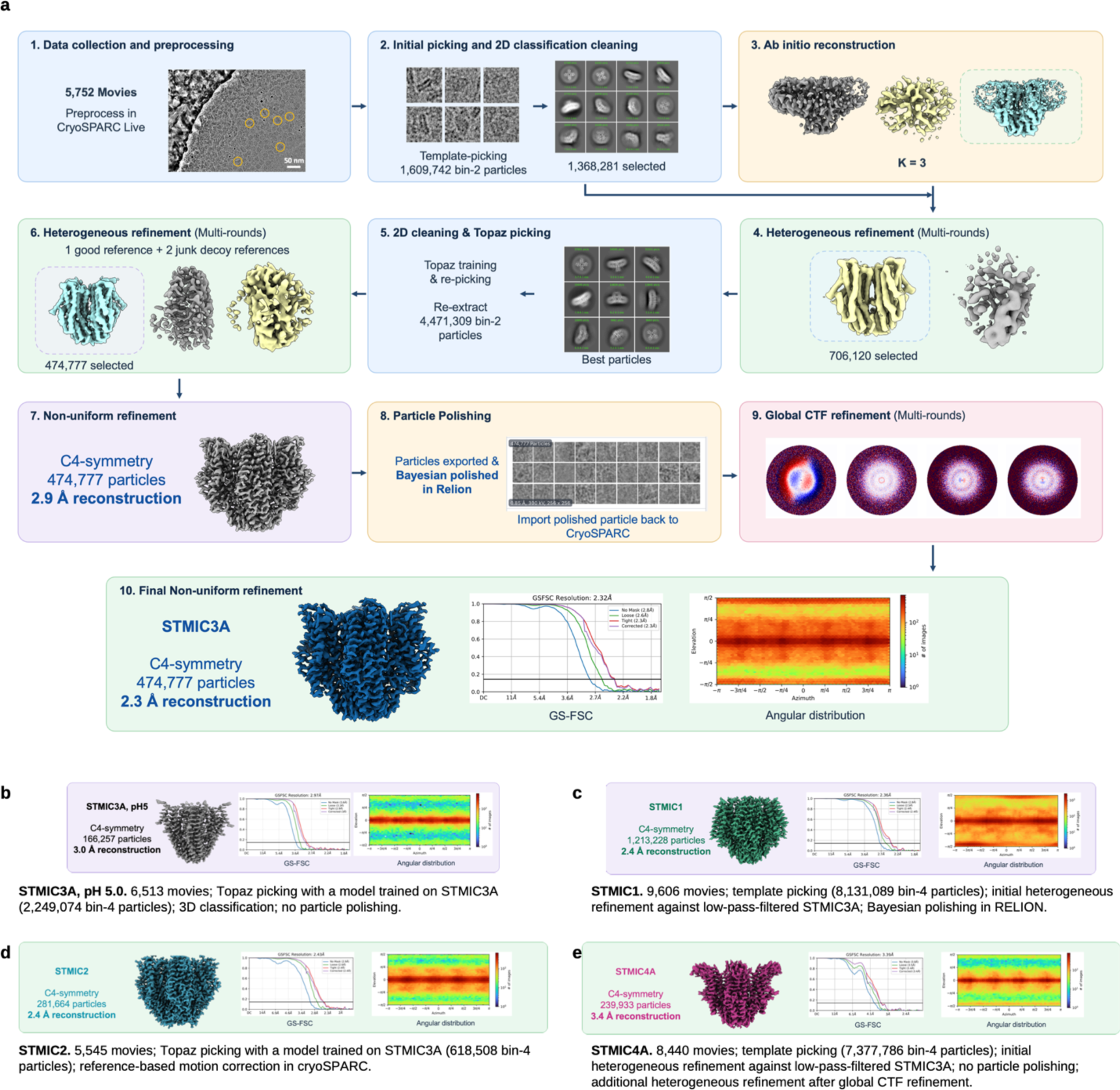
Cryo-EM data processing workflow for STMICs. A representative data processing workflow for STMIC3A at pH 7.4 is shown in (a). Similar structural analyses were performed for STMIC3A at pH 5.0 (b), STMIC1 (c), STMIC2 (d), and STMIC4A (e), with minor adjustments for each dataset. The final reconstructed cryo-EM maps, gold-standard Fourier shell correlation (GS-FSC) curves, and angular distributions of particle orientations are displayed accordingly.

**Extended Data Fig. 7.**
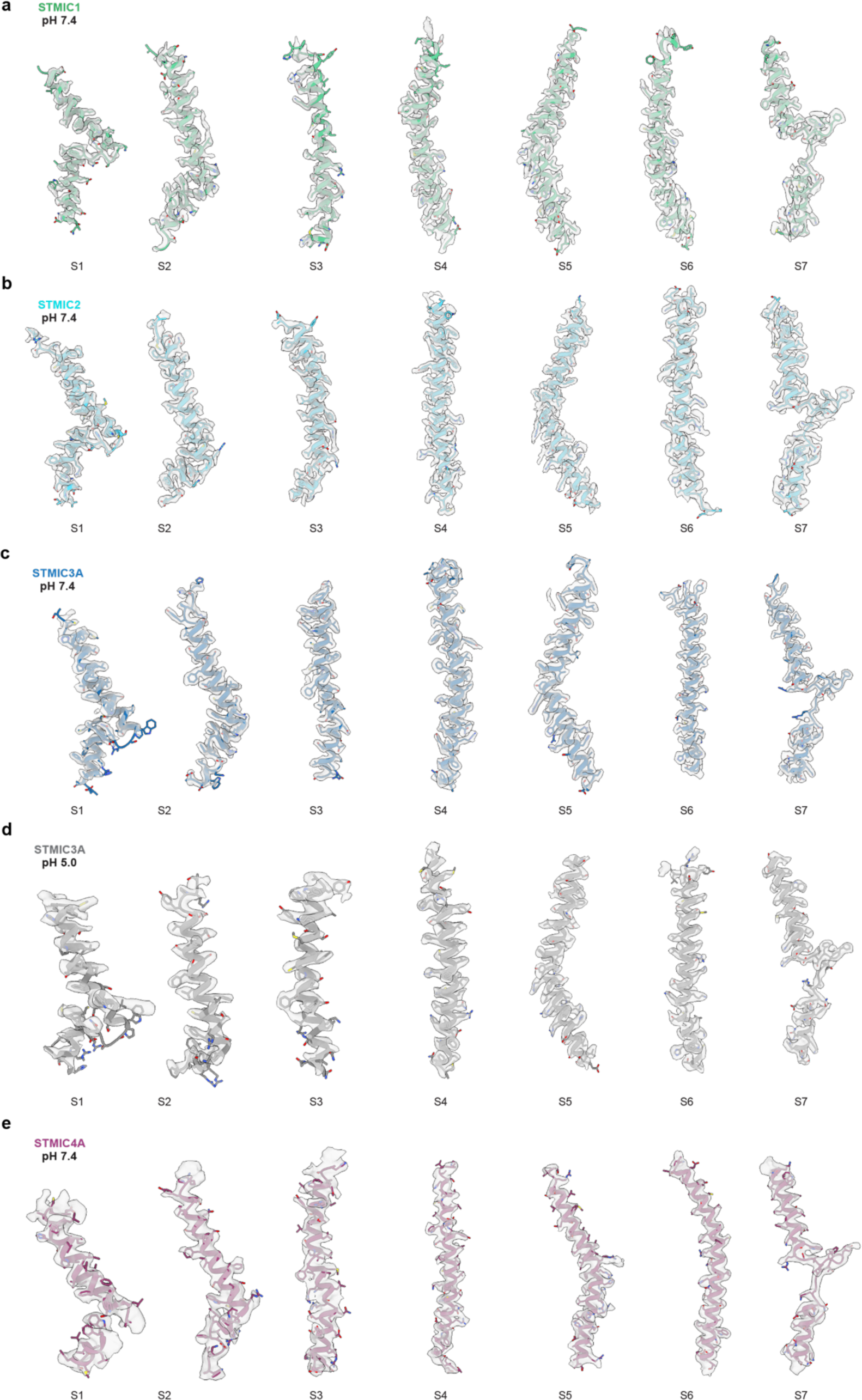
Representative cryo-EM densities of STMIC transmembrane helices. Cryo-EM density (grey, transparent surface) and atomic models of the seven transmembrane helices (S1–S7) of one subunit of STMIC1 (**a**), STMIC2 (**b**), STMIC3A at pH 7.4 (**c**), STMIC3A at pH 5.0 (**d**) and STMIC4A (**e**). Models are shown as cartoon with side chains as sticks and colored by paralog as in Fig. 3. S7 includes the S7a and S7b segments. All maps are sharpened, contoured at 4.0 σ, and displayed within 3 Å of the model.

**Extended Data Fig. 8.**
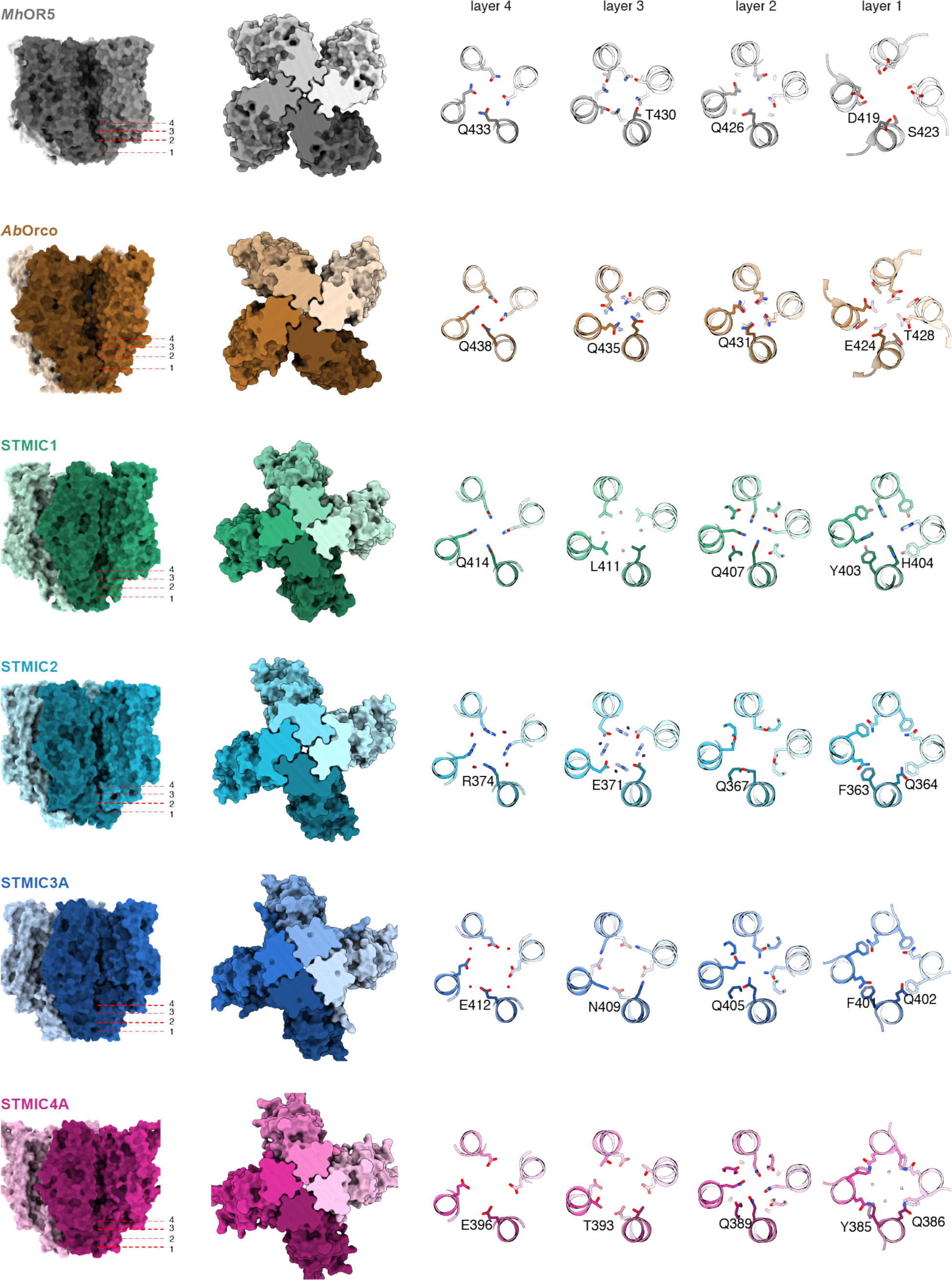
Conservation of the anchor domain. Each row shows one tetramer: *Mh*OR (PDB 7LIC), *Ab*Orco (PDB 6C70), and STMIC1, STMIC2, STMIC3A and STMIC4A. Subunits are shaded identically in all views of a row. First column: molecular surface viewed perpendicular to the four-fold axis, cytoplasmic side down. Dashed lines mark the four slab planes shown in the last four columns. Second column: surface clipped at layer 2 and viewed from the cytoplasm, showing how the four subunits interlock in the anchor domain. Last four columns: 9 Å slabs perpendicular to the four-fold axis, viewed from the cytoplasm in the same orientation as the cut-through. Each slab is centered on one of the S7a positions whose side chains face the pore axis. S7a is shown as cartoon and the core-facing side chains as sticks. Residues are labeled on one subunit.

**Extended Data Fig. 9.**
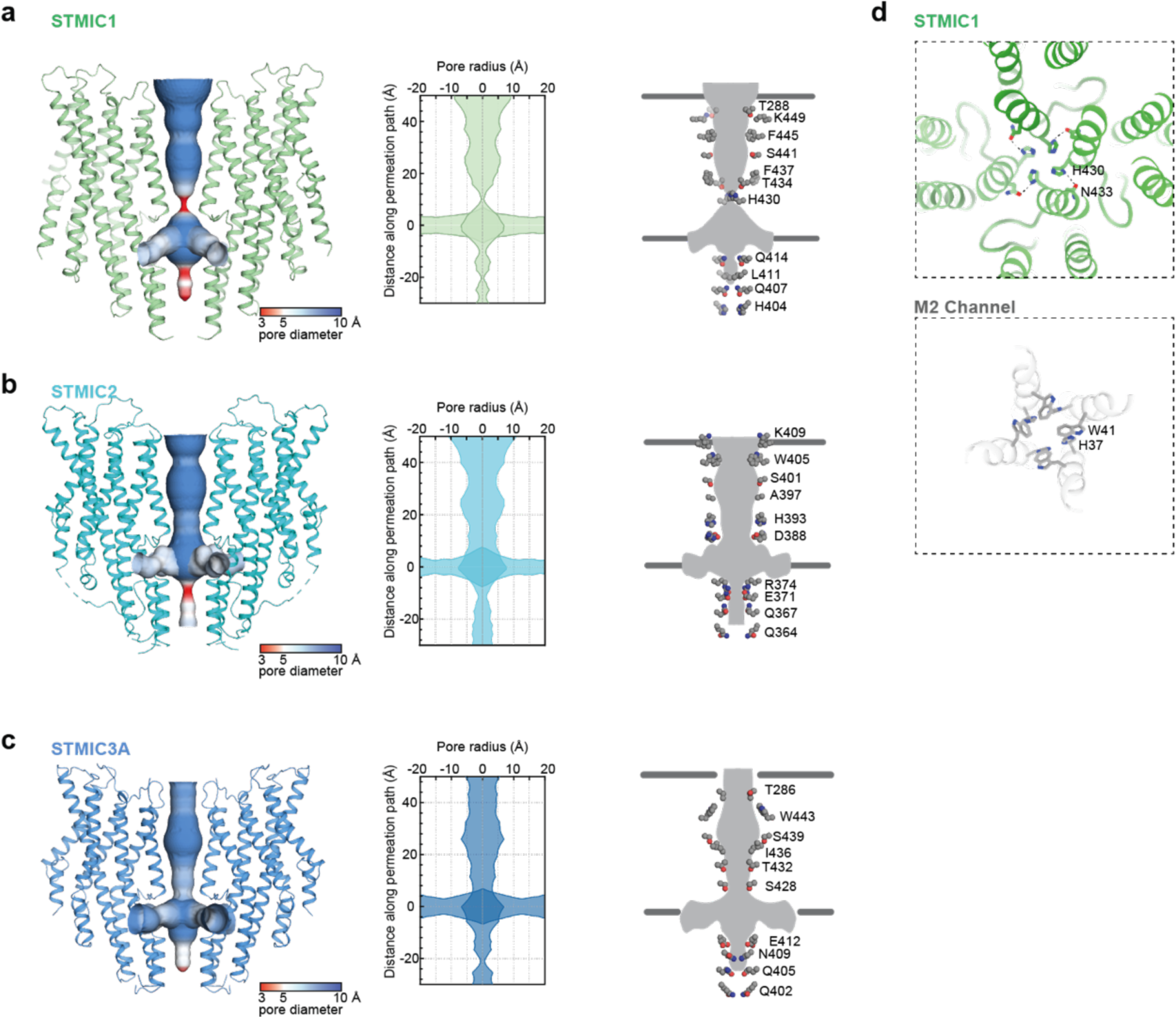
Pore architectures of STMICs. **a–c**, Variation in the pores of STMIC1 (**a**), STMIC2 (**b**) and STMIC3A (**c**) at pH 7.4. Left: pore surface calculated with HOLE, shown with two opposing subunits. Middle: pore radius along the permeation path. Zero is at the level of the lateral-conduit branch point. The horizontal extensions at zero are the lateral conduits. Right: schematic of the pore. Residues whose side chains line the pore are shown as balls. Grey bars mark approximate boundaries of the transmembrane region. **d**, Top-down view, from the extracellular side, of the histidine ring of STMIC1 (top) and the His37 tetrad of the influenza A M2 proton channel (PDB 3LBW; bottom). In STMIC1, His430 from each of the four subunits points into the pore, with adjacent Nε2 atoms 3.8 Å apart. The Nδ1 atom of each His430 forms a hydrogen bond (dashed lines) with Asn433 of the neighboring subunit. For comparison, M2 His37 and Trp41 are shown, with Trp41 being the gate one helical turn away.

**Extended Data Fig. 10.**
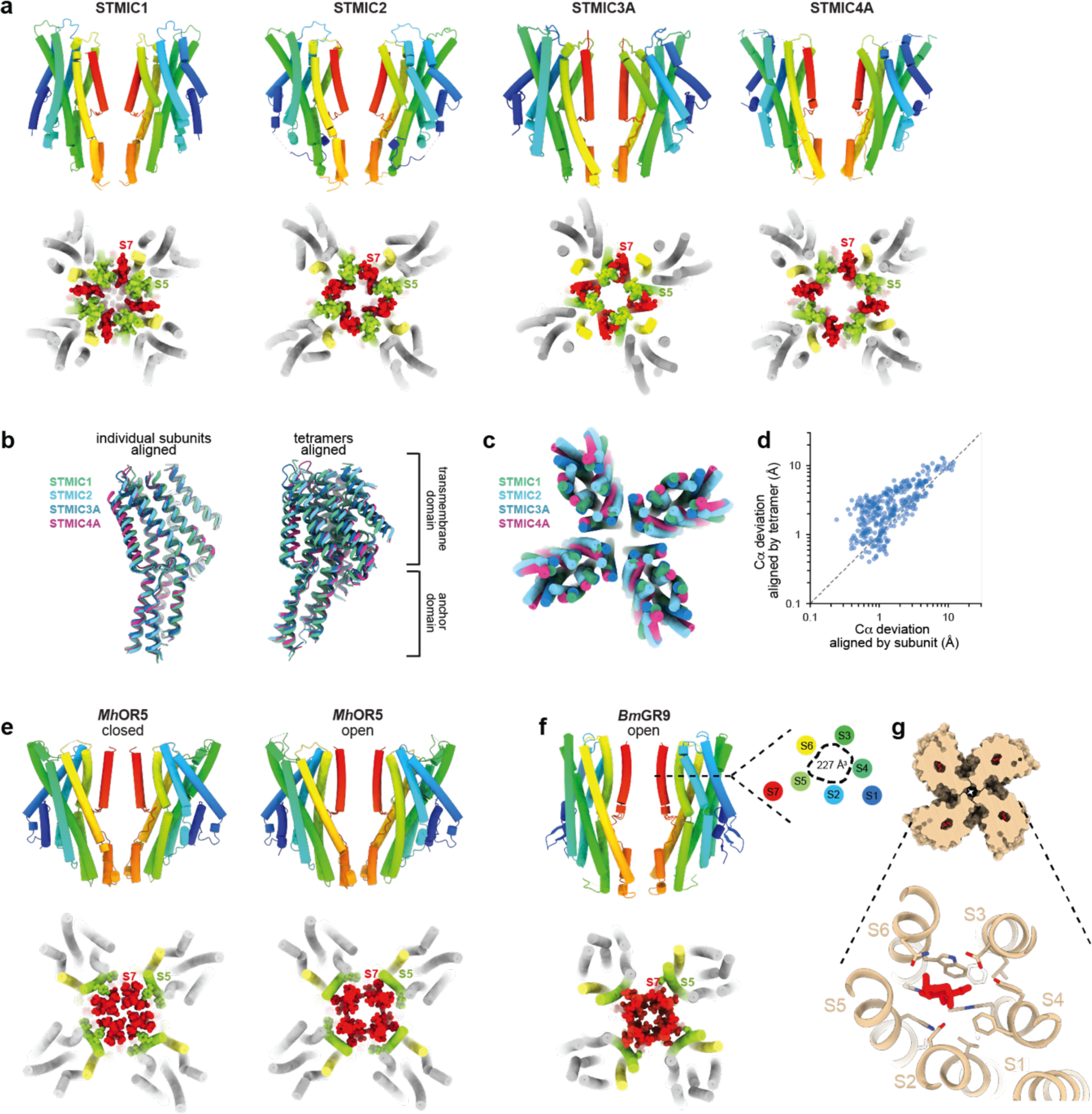
STMICs lack the hydrophobic gate of insect chemoreceptors and vary in how their subunits are arranged. **a**, Comparison of STMIC1, STMIC2, STMIC3A and STMIC4A. Top, two opposing subunits, colored from N terminus (blue) to C terminus (red). Bottom, the extracellular end of the pore viewed from outside the cell. S5 is green, S6 yellow, S7 red and other helices grey; spheres show side chains within 5 Å of adjacent subunit. **b**, Superposition of STMIC1, STMIC2, STMIC3A and STMIC4A. Left, single subunits aligned to each other. Right, whole tetramers aligned, with one subunit shown. The transmembrane and anchor domains are indicated. **c**, The superposed tetramers from **b**, with helices shown as cylinders. **d**, Per-residue Cα deviation of STMIC1, STMIC2 and STMIC4A from STMIC3A after aligning single subunits (x axis) or whole tetramers (y axis). Each point is one STMIC3A residue (median over the three paralogs). Points above the diagonal (dashed) deviate more when whole tetramers are aligned, which reflects differences in how the subunits are arranged around the pore rather than in the fold of each subunit. The CL3 loop (STMIC3A residues 341–400) is excluded. Alignments were fitted on the core residues (pairs within 2 Å kept by iterative pruning), with deviations measured over all aligned residues. **e**, *Mh*OR5 in the closed (PDB 7LIC) and open, eugenol-bound (PDB 7LID) states, shown as in **a**. The S7 helices of the four subunits meet to form the extracellular gate, which widens on ligand binding. **f**, *Bombyx mori* GR9 in the open state (PDB 8UVU), shown as in **a**. Right, the arrangement of S1–S7 at the level of the ligand-binding pocket (dashed line), with the pocket volume. **g**, Cross-section of *Bm*GR9 at the level of the ligand-binding pocket, viewed from the extracellular side (top), with an enlarged view of one subunit showing the bound ligand (fructose, red) and the side chains lining the pocket (bottom).

**Extended Data Fig. 11.**
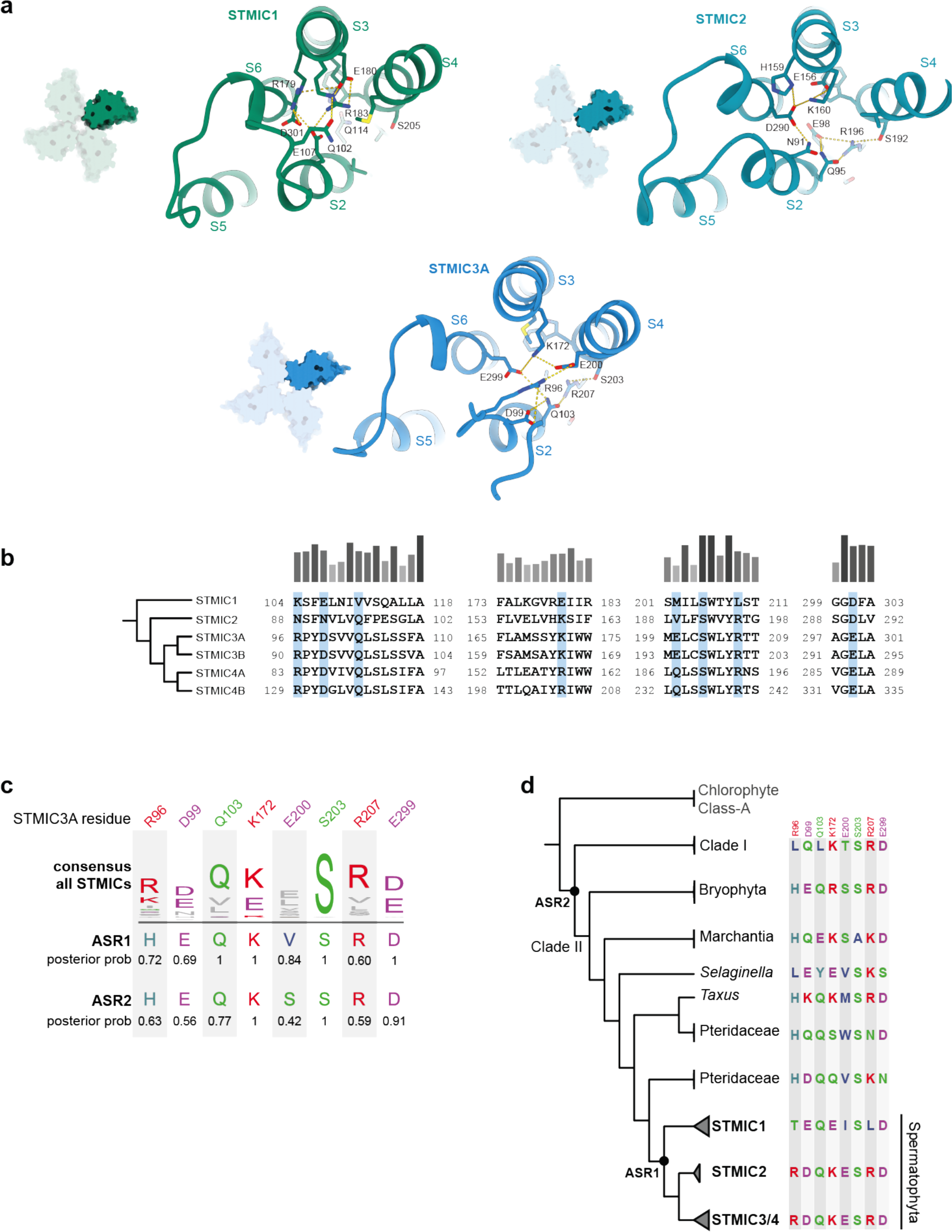
A polar network within the STMIC ligand-binding pocket is conserved and ancestral. **a**, The canonical ligand-binding pocket of STMIC1, STMIC2 and STMIC3A, viewed from the extracellular side. Left, a cross-section of the tetramer with the enlarged subunit highlighted. Right, helices S2–S6 with the pocket-lining side chains as sticks. In each paralog the pocket is filled by a network of charged and polar residues. Dashed yellow lines, hydrogen bonds and salt bridges. STMIC4A is not shown because the local resolution of the pocket was insufficient to place side chains in the pocket with confidence. **b**, Alignment of the *A. thaliana* STMICs over the four regions that line the pocket, ordered by their phylogeny (left). The consensus sequence is shown above, with bars giving per-column conservation (Jalview). Blue columns mark the positions of the eight STMIC3A network residues shown in a (R96, D99, Q103, K172, E200, S203, R207 and E299). **c**, Sequence logos at the eight network positions across all STMICs (top), and the residues inferred at these positions for two ancestors (bottom): ASR1, the last common ancestor of seed-plant STMIC1–4, and ASR2, the last common ancestor of STMIC clades I and II. Numbers below each residue give its posterior probability. Ancestral sequences were reconstructed in IQ-TREE on the final tree (JTT+F+R9). **d**, Residues at the eight network positions in representative STMICs, shown beside a simplified STMIC phylogeny, with the ASR1 and ASR2 nodes marked. Residues in **c** and **d** are colored by chemistry: [basic, red; acidic, magenta; polar, green; hydrophobic, blue; histidine, teal].

**Extended Data Fig. 12.**
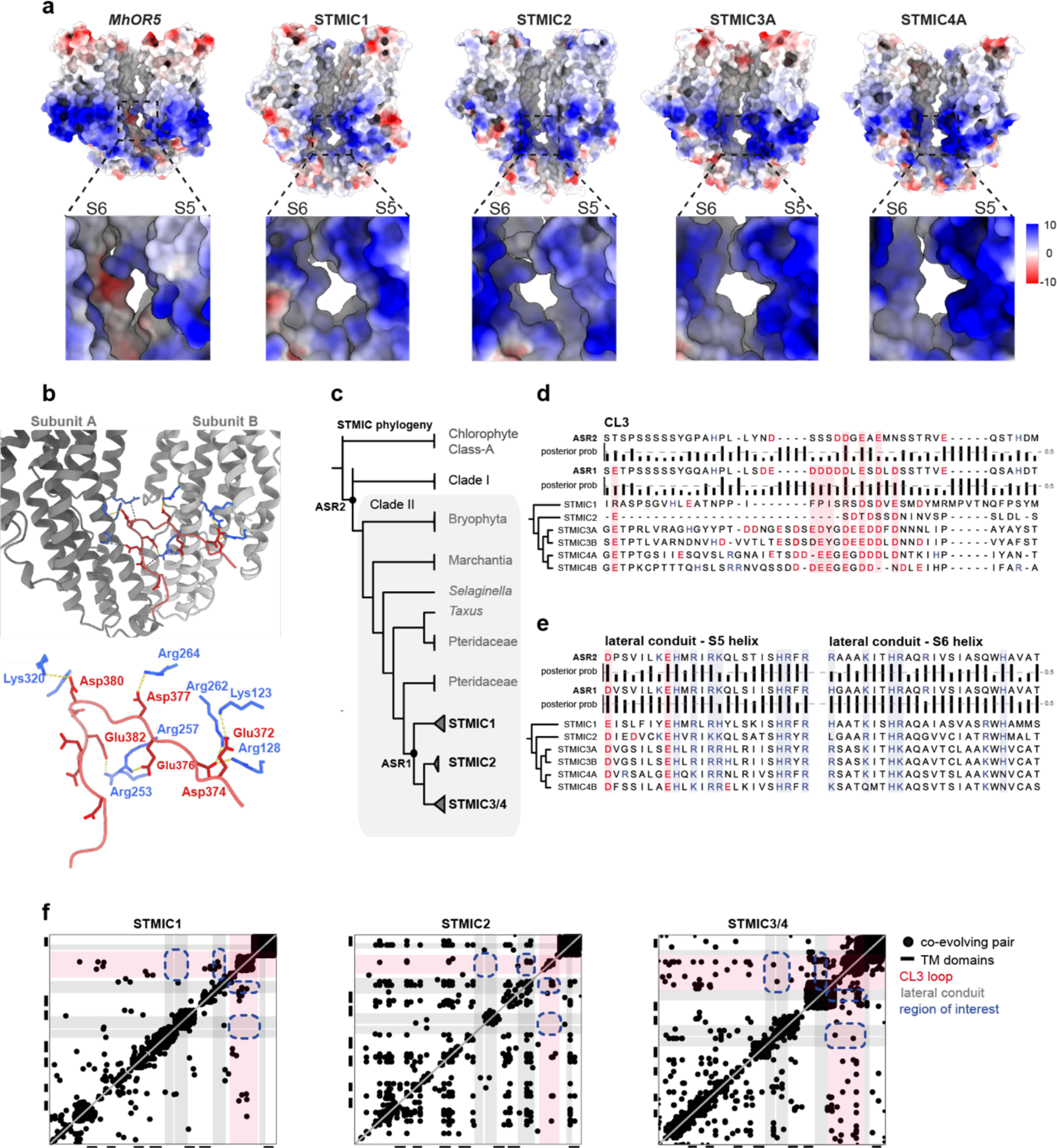
The acidic CL3 loop and the basic lateral conduits are complementary, ancestral and co-evolving. **a**, Electrostatic surface potential of *Mh*OR5 and STMIC1, STMIC2, STMIC3A and STMIC4A, viewed parallel to the membrane (top), with enlarged views of the lateral conduit between S5 and S6 from neighboring subunits (bottom). The CL3 is omitted. The conduit entrances in the STMICs are strongly positively charged, more so than in *Mh*OR5. Potential was calculated with ChimeraX and is colored from [−10] (red) to [+10] kT/e (blue). **b**, The CL3 of one STMIC3A subunit docked into the lateral conduit formed by neighboring subunits. Top, overview. Bottom, enlarged view showing acidic loop residues (red; Glu372, Glu376, Asp380, Glu382) paired with basic residues lining the conduit (blue; Lys123, Arg128, Arg253, Arg257, Arg262, Arg264, Lys320). Dashed lines, salt bridges. **c**, Simplified STMIC phylogeny showing the reconstructed ancestors ASR2 (the last common ancestor of clades I and II) and ASR1 (the last common ancestor of seed-plant STMIC1–4). **d, e**, Alignment of the CL3 (**d**) and of the S5 and S6 residues that line the lateral conduit (**e**) for the six *A. thaliana* STMICs and the reconstructed ancestors ASR1 and ASR2. Bars give the posterior probability of each ancestral residue; the dashed line marks 0.5. Acidic residues are in red and basic residues (including histidine) in blue. Shading marks [positions with conserved charge]. Note that basic conduit residues are present in both ancestors. Long acidic stretches in CL3 are more variable and expanded in the STMIC3/4 lineage. **f**, Co-evolution between residue pairs within the STMIC1, STMIC2 and STMIC3/4 clades. Each dot is a pair of alignment positions whose properties are significantly correlated across sequences (Pearson correlation, P < 0.001). Shading marks the CL3 (pink) and the lateral-conduit residues (grey). Blue dashed outlines mark co-evolving pairs between CL3 and the conduit. Black bars on the axes mark the transmembrane helices.

**Extended Data Fig. 13.**
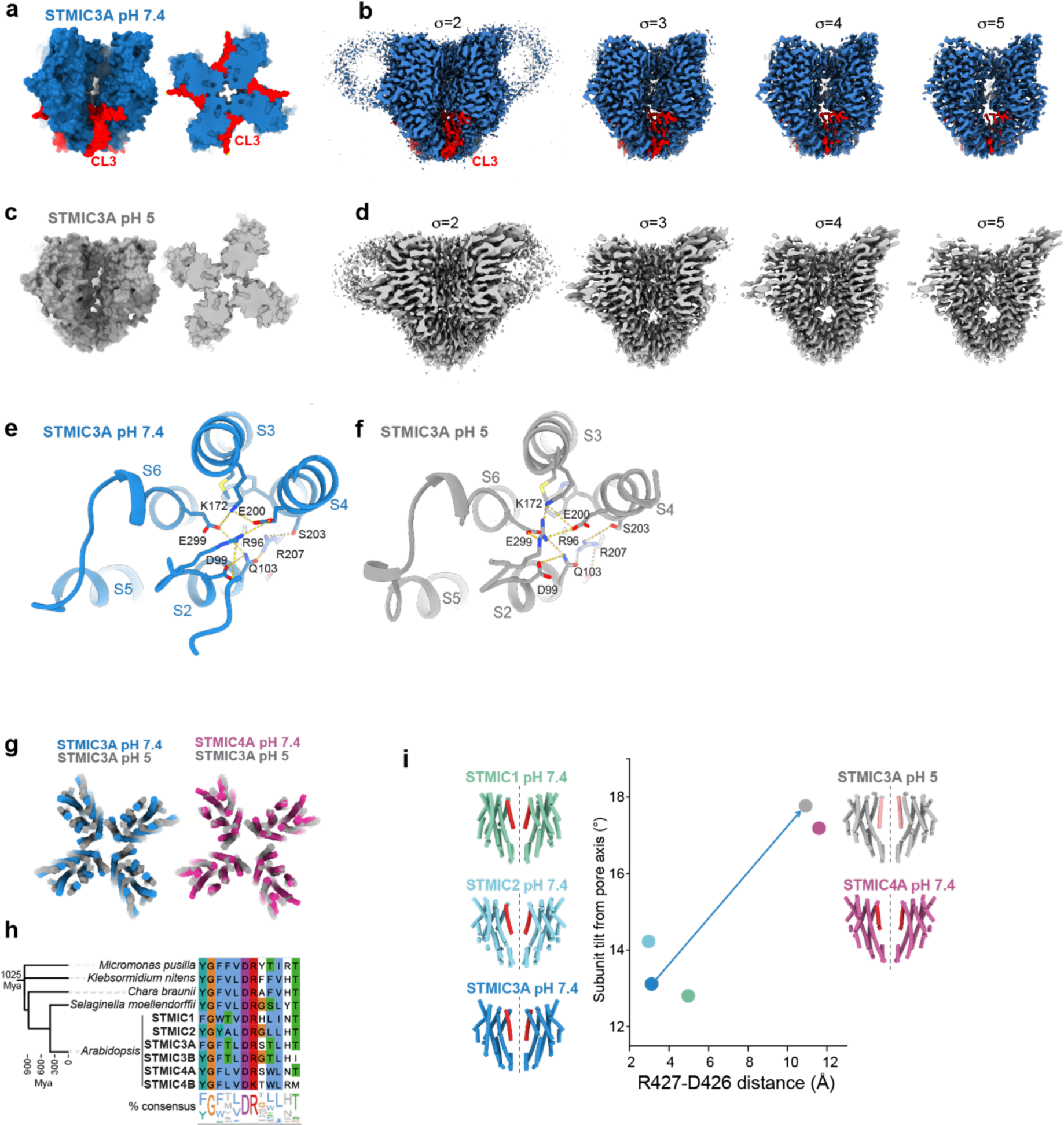
Acidic pH releases cytoplasmic loop 3 (CL3) from the lateral conduits of STMIC3A. **a-d**, Surface representations of STMIC3A at pH 7.4 (**a**) and pH 5.0 (**c**) (left) with cross-section at the level of the lateral conduits, viewed from the cytoplasmic side (right). At pH 7.4 CL3 (red) fills the conduits between adjacent subunits. At pH 5.0 the conduits are vacant. **b,d**, cryo-EM density maps of STMIC3A determined at pH 7.4 (**b**) (top, blue) and pH 5.0 (**d**) (bottom, grey). Maps are shown at increasing contour levels (σ = 2–5). Density for the CL3 loop (red) is present at pH 7.4 at every threshold but is absent at pH 5.0 even at low threshold. **e, f**, Polar network in the STMIC3A binding pocket at pH 7.4 (**e**) and pH 5.0 (**f**) is largely preserved at different pH, suggesting that low pH releases CL3 without rearranging the core of the subunit. **g,** STMIC3A at pH 5 (grey) superposed on STMIC3A at pH 7.4 (blue, left) or STMIC4A at pH 7.4 (magenta, right), viewed along the pore axis. Helices are shown as cylinders. The subunit arrangement of STMIC3A at pH 5 more closely resembles that of STMIC4A than that of STMIC3A at pH 7.4. **h,** Alignment of the region surrounding D426 and R427 in STMICs from representative green plants and the six *A. thaliana* paralogs, shown beside a time-calibrated species tree (Mya, million years ago). Sequence logo, residue frequencies across all STMICs. The aspartate is conserved in all sequences shown, and the arginine in all but STMIC4B, where it is a lysine. **i,** Subunit tilt plotted against the distance between R427 and D426 of the adjacent subunit (STMIC3A numbering). Distance is the shortest separation between the arginine side-chain nitrogens and the aspartate carboxylate oxygens. Tilt is the angle between the pore axis and the line joining the centroids of the anchor domain and the extracellular quarter of S1–S6. Points are colored as in the adjacent structures, which show two opposing subunits with S7b in red (light red at pH 5) and the pore axis dashed. The arrow connects STMIC3A at pH 7.4 and pH 5.

## Supplementary Information

**Extended Video 1 mCitrine–STMIC1 localizes to membranes surrounding the nucleus in guard cells.**

Three-dimensional rendering of a confocal stack through a stomatal complex of a 7-day-old seedling expressing mCitrine–STMIC1 from its native promoter (yellow), with chloroplast autofluorescence in red. The volume rotates through 360° about its vertical axis. The signal outlines membranes surrounding the nucleus and extending through the cytoplasm, consistent with endoplasmic reticulum localization.

**Extended Video 2 mCitrine–STMIC2 localizes to invaginated intracellular membranes in guard cells.**

Rendering as in Supplementary Video 1, for a seedling expressing mCitrine–STMIC2 from its native promoter (yellow; chloroplast autofluorescence, red). The signal outlines large invaginated membrane compartments that fill most of the cell volume, characteristic of the tonoplast.

**Extended Video 3 mCitrine–STMIC3A localizes to invaginated intracellular membranes in guard cells.**

Rendering as in Supplementary Video 1, for a seedling expressing mCitrine–STMIC3A from its native promoter (yellow; chloroplast autofluorescence, red). As for STMIC2, the signal outlines invaginated membranes characteristic of the tonoplast.

---

**Table S1.** *STMIC*-cell markers from scPlantDB.

| **Gene** | **Marker for** |
|---|---|
| *STMIC1* | n/a |
| *STMIC2* | guard cell |
| *STMIC3A* | guard cell, lateral root cap, root endodermis |
| *STMIC3B* | phloem, lateral root cap, root cap, root cortex, protoxylem, root hair, companion cell, sieve element |
| *STMIC4A* | protoxylem, companion cell, pericycle, phloem, non-hair cell, vegetative nuclei |
| *STMIC4B* | non-hair cell, root cap |

**Table S2.** Cryo-EM data collection, refinement and validation statistics.

|  | STMIC1 | STMIC2 | STMIC3A pH 7.4 | STMIC3A pH 5.0 | STMIC4A |
|---|---|---|---|---|---|
| **Data collection and processing** |  |  |  |  |  |
| Magnification | 105,000x | 105,000x | 105,000x | 105,000x | 105,000x |
| Voltage (kV) | 300 | 300 | 300 | 300 | 300 |
| Electron dose (e-/Å<sup>2</sup>) | 50 | 50 | 50 | 50 | 50 |
| Defocus range (μm) | -0.8~-1.5 | -0.8~-1.5 | -0.8~-1.5 | -0.8~-1.5 | -0.8~-1.5 |
| Pixel size (Å) | 0.847 | 0.86 | 0.847 | 0.847 | 0.847 |
| Symmetry | C4 | C4 | C4 | C4 | C4 |
| Initial particle images | 8,131,089 | 618,508 | 1,609,742 | 2,249,074 | 7,377,786 |
| Final particle images | 1,213,228 | 281,664 | 474,777 | 166,257 | 239,933 |
| Map resolution (Å) | 2.4 | 2.4 | 2.3 | 3.0 | 3.4 |
| FSC threshold | 0.143 | 0.143 | 0.143 | 0.143 | 0.143 |
| **Refinement** |  |  |  |  |  |
| Map sharpening *B* factor (Å<sup>2</sup>) | -86.6 | -94.1 | -77.1 | -126.1 | -127.7 |
| Model composition |  |  |  |  |  |
| Non-hydrogen atoms | 11,348 | 12,412 | 12,408 | 10,476 | 11,000 |
| Protein residues | 1,416 | 1,552 | 1,536 | 1,284 | 1,356 |
| Ligands | - | - | - | - | - |
| *B* factors (Å<sup>2</sup>) |  |  |  |  |  |
| Protein | 128.14 | 104.58 | 95.36 | 188.64 | 130.60 |
| Ligand | - | - | - | - | - |
| R.m.s. deviations |  |  |  |  |  |
| Bond lengths (Å) | 0.002 | 0.003 | 0.001 | 0.002 | 0.002 |
| Bond angles (<sup>o</sup>) | 0.495 | 0.859 | 0.415 | 0.534 | 0.474 |
| Validation |  |  |  |  |  |
| MolProbity score | 1.25 | 0.99 | 0.95 | 1.32 | 1.23 |
| Clashscore | 4.87 | 2.15 | 1.89 | 5.79 | 4.55 |
| Rotamer outliers (%) | 0.63 | 0.87 | 0.29 | 0.60 | 0 |
| CaBLAM outliers (%) | 0.29 | 0.27 | 0.53 | 1.00 | 0 |
| Ramachandran plot |  |  |  |  |  |
| Favored (%) | 98.28 | 98.42 | 99.21 | 99.04 | 98.47 |
| Allowed (%) | 1.72 | 1.58 | 0.79 | 0.96 | 1.53 |
| Disallowed (%) | 0.00 | 0.00 | 0.00 | 0.00 | 0.00 |

**Table S3.**
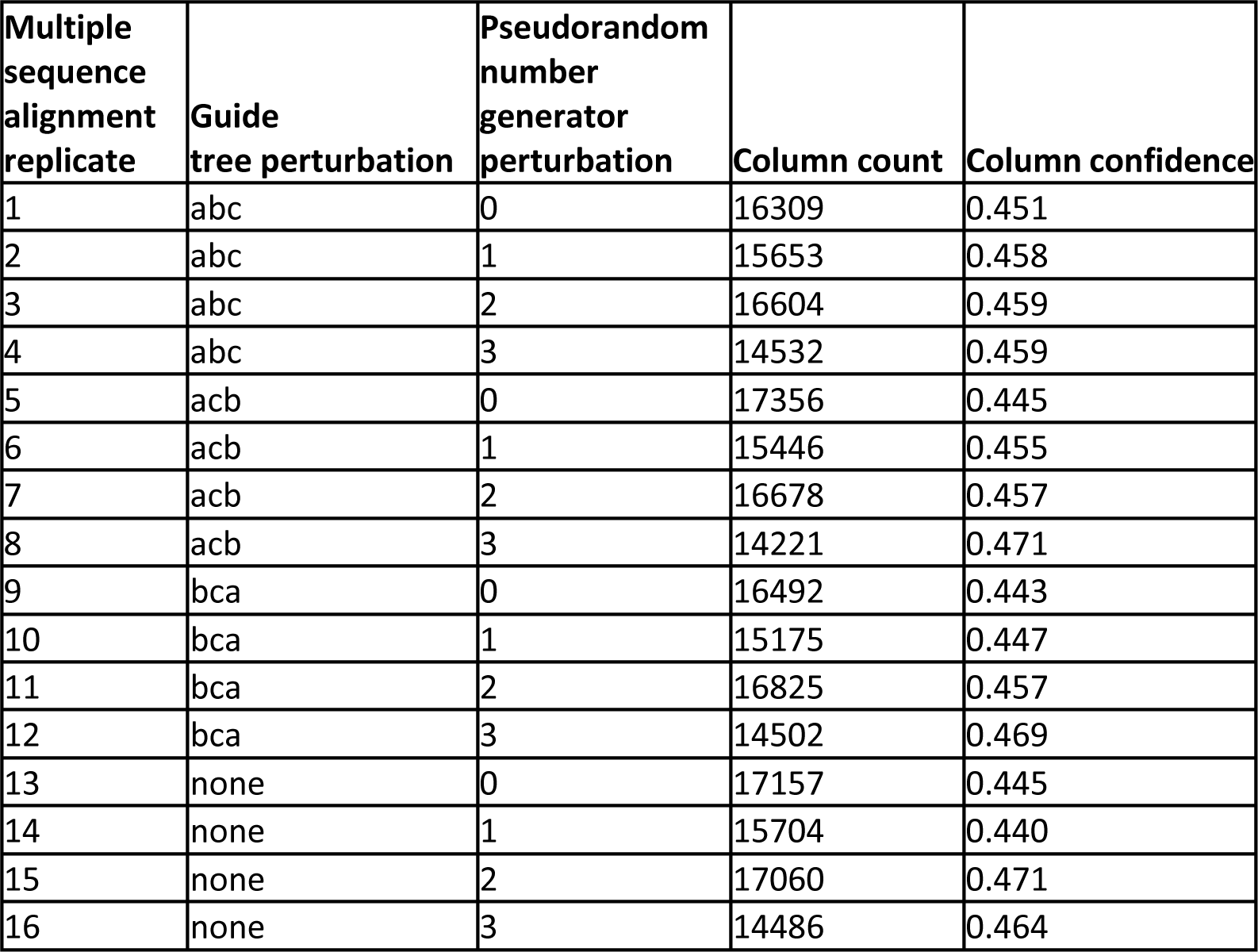
Multiple sequence alignment ensemble analysis.

**Table S4.** Rogue sequences excluded from final phylogeny. RogueNaRok analysis and rogue taxa which negatively affected alignment quality due to substantial sequence divergence and/or convergence (see Materials & Methods). RogueNaRok Scores represent the sum of support value improvements after pruning that sequence. The sequences shown here were removed from the final phylogenetic analysis in order to improve final MSA quality.

| **Species** | **NCBI accession** | **RogueNaRok score** |
|---|---|---|
| *Camelina sativa* | XP_019093946.1 | 1.75 |
| *Linum tenue* | CAI0376269.1 | 1.1875 |
| *Andrographis paniculata* | XP_051134819.1 | 1.1875 |
| *Buddleja alternifolia* | KAG8385775.1 | 0.8125 |
| *Erigeron canadensis* | XP_043628178.1 | 0.6875 |
| *Genlisea aurea* | EPS58234.1 | 0.6875 |
| *Sesbania bispinosa* | KAJ1428699.1 | 0.6875 |
| *Durio zibethinus* | XP_022726803.1 | 0.666667 |
| *Cinnamomum micranthum f. kanehirae* | RWR95927.1 | 0.666667 |
| *Impatiens glandulifera* | XP_047338987.1 | 0.645833 |
| *Eutrema salsugineum* | XP_024012325.1 | 0.5625 |
| *Diospyros lotus* | XP_052207696.1 | 0.520833 |
| *Genlisea aurea* | EPS69426.1 | 0.1875 |
| *Tripterygium wilfordii* | XP_038685202.1 | 0.145833 |
| *Erigeron canadensis* | XP_043611561.1 | 0.083333 |
| *Cephalotus follicularis* | GAV85876.1 | 0.083333 |
| *Prosopis alba* | XP_028778785.1 | 0.083333 |
| *Andrographis paniculata* | XP_051128153.1 | 0.083333 |
| *Setaria viridis* | XP_034605183.1 | 0.0625 |
| *Mikania micrantha* | KAD4178779.1 | 0.041667 |
| *Erythranthe guttata* | XP_012841775.1 | 0.041667 |
| *Digitaria exilis* | KAF8653708.1 | 0.041667 |
| *Dorcoceras hygrometricum* | KZV51232.1 | 0.041667 |
| *Selaginella moellendorffii* | XP_002987712.2 | 0.020833 |

**Table S5.**
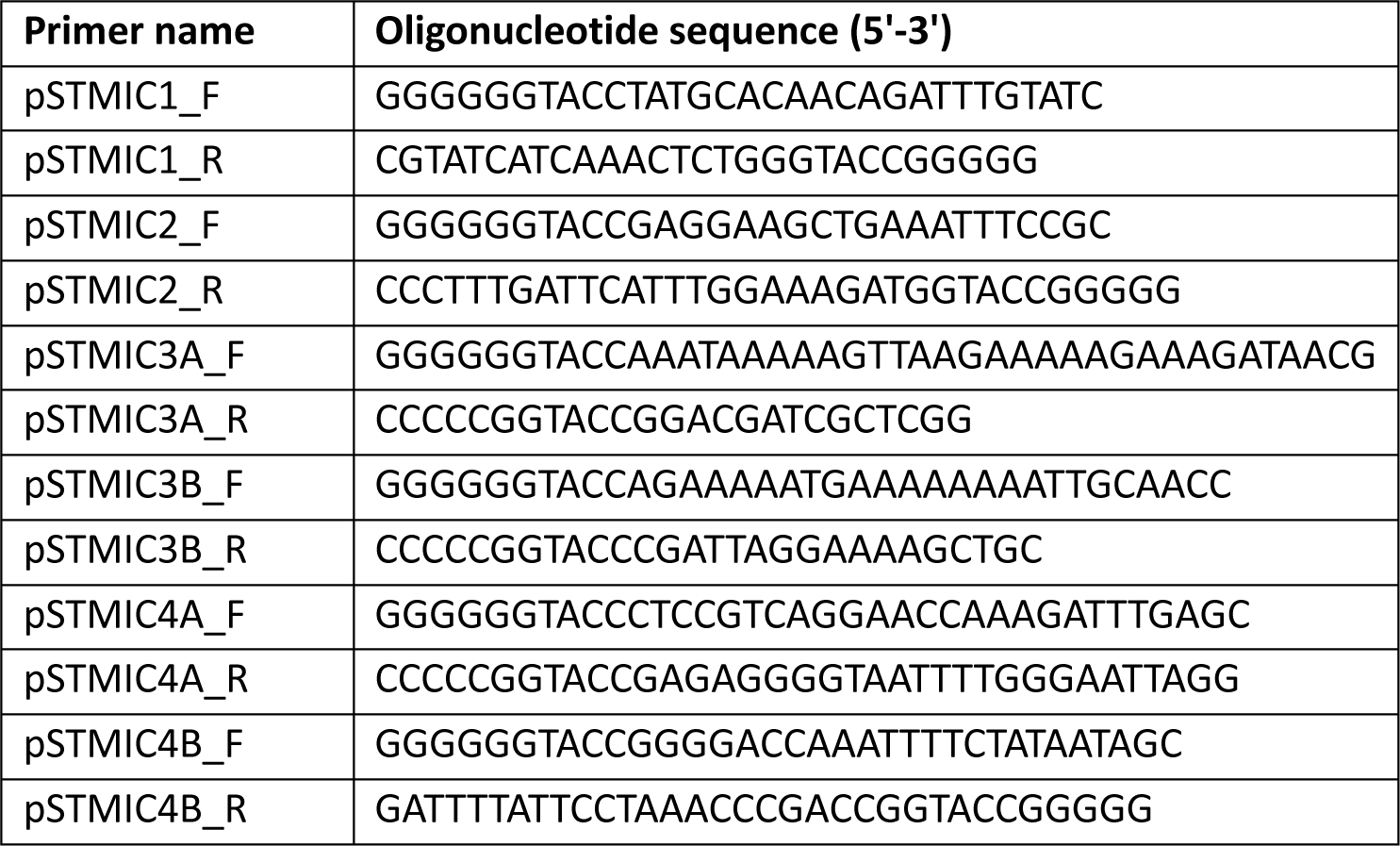
*STMIC* cloning oligonucleotides.

**Table S6.**
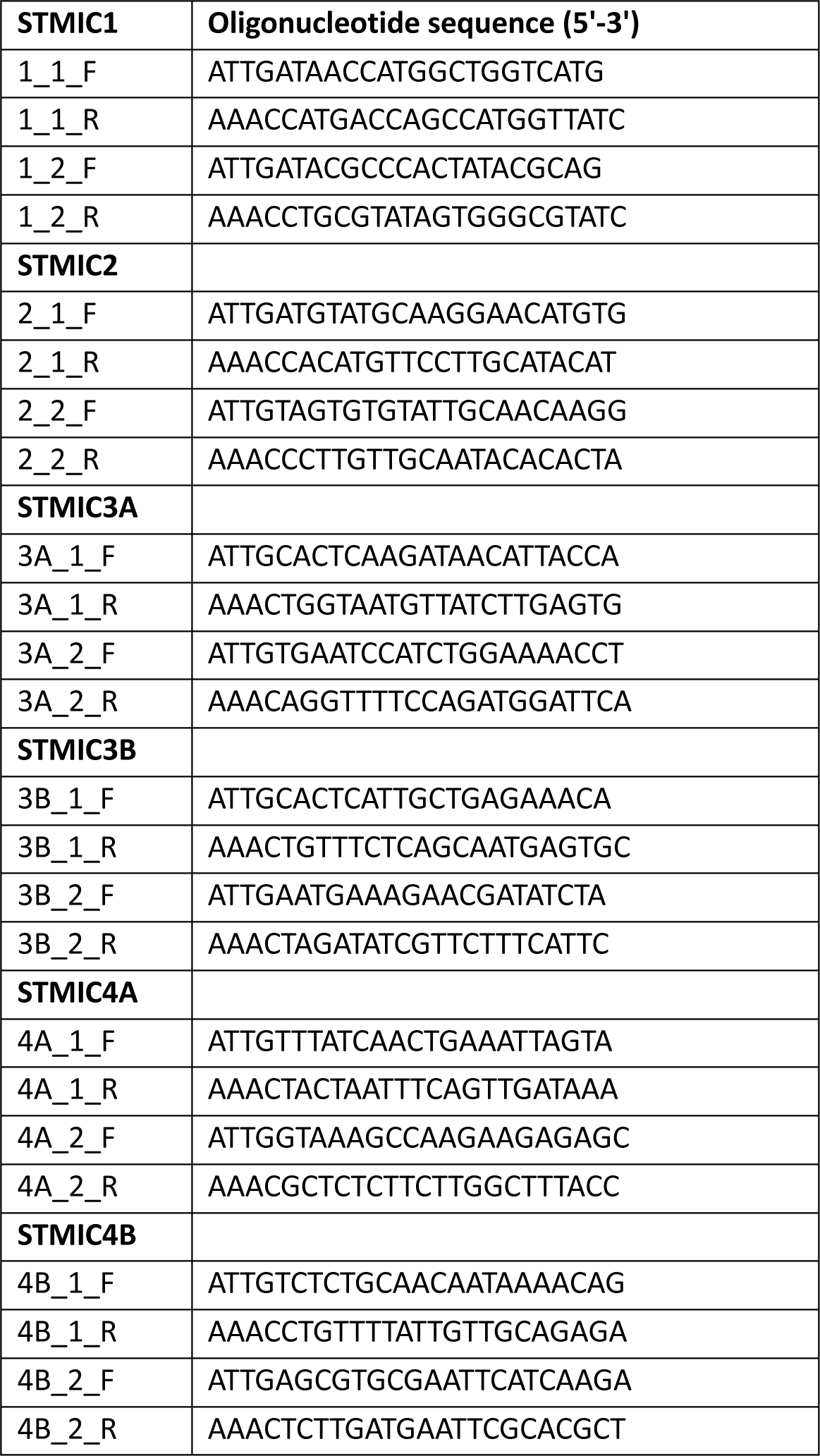
CRISPR-Cas9 gRNA oligonucleotides.

## Notes

### Competing Interest Statement

The authors have declared no competing interest.

## References

1. Vosshall, L. B., Amrein, H., Morozov, P. S., Rzhetsky, A. & Axel, R. A spatial map of olfactory receptor expression in the Drosophila antenna. Cell 96, 725–736 (1999).

2. Clyne, P. J., Warr, C. G. & Carlson, J. R. Candidate taste receptors in Drosophila. Science 287, 1830–1834 (2000).

3. Wicher, D. et al. Drosophila odorant receptors are both ligand-gated and cyclic-nucleotide-activated cation channels. Nature 452, 1007–1011 (2008).

4. Sato, K. et al. Insect olfactory receptors are heteromeric ligand-gated ion channels. Nature 452, 1002–1006 (2008).

5. Benton, R., Sachse, S., Michnick, S. W. & Vosshall, L. B. Atypical Membrane Topology and Heteromeric Function of Drosophila Odorant Receptors In Vivo. PLoS Biol. 4, e20 (2006).

6. Robertson, H. M. Molecular Evolution of the Major Arthropod Chemoreceptor Gene Families. Annu. Rev. Entomol. 64, 227–242 (2019).

7. Frank, H. M. et al. Structural basis of ligand specificity and channel activation in an insect gustatory receptor. Cell Rep. 43, (2024).

8. Gomes, J. V. et al. The molecular basis of sugar detection by an insect taste receptor. Nature 629, 228–234 (2024).

9. Ma, D. et al. Structural basis for sugar perception by Drosophila gustatory receptors. Science 383, 1–15 (2024).

10. Zhao, J., Chen, A. Q., Ryu, J. & del Mármol, J. Structural basis of odor sensing by insect heteromeric odorant receptors. Science 384, 1460–1467 (2024).

11. Wang, Y. et al. Structural basis for odorant recognition of the insect odorant receptor OR-Orco heterocomplex. Science 384, 1453–1460 (2024).

12. del Mármol, J., Yedlin, M. A. & Ruta, V. The structural basis of odorant recognition in insect olfactory receptors. Nature 597, 126–131 (2021).

13. Butterwick, J. A. et al. Cryo-EM structure of the insect olfactory receptor Orco. Nature 560, 447– 452 (2018).

14. Wang, J. et al. Cryo-EM structures of Drosophila OR67d–Orco complexes reveal insect pheromone sensing mechanism. Cell Research 2026 36:8 36, 595–610 (2026).

15. Paknejad, N. et al. The structural logic of insect olfactory receptor assembly and gating. bioRxiv 2026.08.14.744483 (2026) doi:10.64898/2026.08.14.744483.

16. Benton, R. & Himmel, N. J. Structural screens identify candidate human homologs of insect chemoreceptors and cryptic Drosophila gustatory receptor-like proteins. Elife 12, (2023).

17. Himmel, N. J., Moi, D. & Benton, R. Remote homolog detection places insect chemoreceptors in a cryptic protein superfamily spanning the tree of life. Current Biology 33, 5023–5033.e4 (2023).

18. Benton, R., Dessimoz, C. & Moi, D. A putative origin of the insect chemosensory receptor superfamily in the last common eukaryotic ancestor. Elife 9, 1–15 (2020).

19. Benton, R. Multigene Family Evolution: Perspectives from Insect Chemoreceptors. Trends Ecol. Evol. 30, 590–600 (2015).

20. Gray, A., Liu, L. & Facette, M. Flanking Support: How Subsidiary Cells Contribute to Stomatal Form and Function. Front. Plant Sci. 11, (2020).

21. Andrés, Z. et al. Control of vacuolar dynamics and regulation of stomatal aperture by tonoplast potassium uptake. Proc. Natl. Acad. Sci. U. S. A. 111, E1806–E1814 (2014).

22. De Angeli, A., Zhang, J., Meyer, S. & Martinoia, E. AtALMT9 is a malate-activated vacuolar chloride channel required for stomatal opening in Arabidopsis. Nature Communications 2013 4:1 4, 1804-(2013).

23. Vahisalu, T. et al. SLAC1 is required for plant guard cell S-type anion channel function in stomatal signalling. Nature 452, 487–491 (2008).

24. Shimazaki, K. I., Doi, M., Assmann, S. M. & Kinoshita, T. Light regulation of stomatal movement. Annu. Rev. Plant Biol. 58, 219–247 (2007).

25. Ando, E. & Kinoshita, T. Red Light-Induced Phosphorylation of Plasma Membrane H+-ATPase in Stomatal Guard Cells. Plant Physiol. 178, 838 (2018).

26. Inoue, S. I. & Kinoshita, T. Blue Light Regulation of Stomatal Opening and the Plasma Membrane H+-ATPase. Plant Physiol. 174, 531–538 (2017).

27. Kinoshita, T. & Shimazaki, K. I. Blue light activates the plasma membrane H(+)-ATPase by phosphorylation of the C-terminus in stomatal guard cells. EMBO J. 18, 5548–5558 (1999).

28. Shen, J. et al. Organelle pH in the Arabidopsis endomembrane system. Mol. Plant 6, 1419–1437 (2013).

29. Martinière, A. et al. In Vivo Intracellular pH Measurements in Tobacco and Arabidopsis Reveal an Unexpected pH Gradient in the Endomembrane System. Plant Cell 25, 4028–4043 (2013).

30. Sukomon, N., Fan, C. & Nimigean, C. M. Ball-and-Chain Inactivation in Potassium Channels. Annu. Rev. Biophys. 52, 91–111 (2023).

31. Li, Y. et al. Structure of the Arabidopsis guard cell anion channel SLAC1 suggests activation mechanism by phosphorylation. Nature Communications 2022 13:1 13, 2511-(2022).

32. Jumper, J. et al. Highly accurate protein structure prediction with AlphaFold. Nature 2021 596:7873 596, 583–589 (2021).

33. Joseph, R. M. & Carlson, J. R. Drosophila Chemoreceptors: A Molecular Interface Between the Chemical World and the Brain. Trends Genet. 31, 683–695 (2015).

34. De La Fuente Van Bentem, S., et al. Site-specific phosphorylation profiling of Arabidopsis proteins by mass spectrometry and peptide chip analysis. J. Proteome Res. 7, 2458–2470 (2008).

35. Qin, L. et al. Mechanistic insights into phosphoactivation of SLAC1 in guard cell signaling. Proc. Natl. Acad. Sci. U. S. A. 121, e2323040121 (2024).

36. Bak, G. et al. Rapid structural changes and acidification of guard cell vacuoles during stomatal closure require phosphatidylinositol 3,5-bisphosphate. Plant Cell 25, 2202–2216 (2013).

37. Sharma, M. et al. Insight into the mechanism of the influenza A proton channel from a structure in a lipid bilayer. Science 330, 509–512 (2010).

38. Hallgren, J. et al. DeepTMHMM predicts alpha and beta transmembrane proteins using deep neural networks. bioRxiv 2022.04.08.487609 (2022) doi:10.1101/2022.04.08.487609.

39. Kalyaanamoorthy, S., Minh, B. Q., Wong, T. K. F., Von Haeseler, A. & Jermiin, L. S. ModelFinder: fast model selection for accurate phylogenetic estimates. Nature Methods 2017 14:6 14, 587–589 (2017).

40. Ødum, M. T. et al. DeepLoc 2.1: multi-label membrane protein type prediction using protein language models. Nucleic Acids Res. 52, W215–W220 (2024).

41. Lindsey, B. E., Rivero, L., Calhoun, C. S., Grotewold, E. & Brkljacic, J. Standardized Method for High-throughput Sterilization of Arabidopsis Seeds. J. Vis. Exp. 2017, 56587 (2017).

42. Clough, S. J. & Bent, A. F. Floral dip: a simplified method for Agrobacterium-mediated transformation of Arabidopsis thaliana. Plant J. 16, 735–743 (1998).

43. Logemann, E., Birkenbihl, R. P., Ülker, B. & Somssich, I. E. An improved method for preparing Agrobacterium cells that simplifies the Arabidopsis transformation protocol. Plant Methods 2, (2006).

44. Hofgen, R. & Willmitzer, L. Storage of competent cells for Agrobacterium transformation. Nucleic Acids Res. 16, 9877 (1988).

45. Kurihara, D., Mizuta, Y., Sato, Y. & Higashiyama, T. ClearSee: a rapid optical clearing reagent for whole-plant fluorescence imaging. Development 142, 4168–4179 (2015).

46. Ursache, R., Andersen, T. G., Marhavý, P. & Geldner, N. A protocol for combining fluorescent proteins with histological stains for diverse cell wall components. Plant J. 93, 399–412 (2018).

47. Stuttmann, J. et al. Highly efficient multiplex editing: one-shot generation of 8× Nicotiana benthamiana and 12× Arabidopsis mutants. Plant J. 106, 8–22 (2021).

48. Labun, K. et al. CHOPCHOP v3: expanding the CRISPR web toolbox beyond genome editing. Nucleic Acids Res. 47, W171–W174 (2019).

49. Shimada, T. L., Shimada, T. & Hara-Nishimura, I. A rapid and non-destructive screenable marker, FAST, for identifying transformed seeds of Arabidopsis thaliana. Plant J. 61, 519–528 (2010).

50. Zi-Piao, Y. et al. Investigation on CO2-response model of stomatal conductance for plants. Chinese Journal of Plant Ecology 45, 420–428 (2021).

51. Toh, S. et al. Identification and Characterization of Compounds that Affect Stomatal Movements. Plant Cell Physiol. 59, 1568–1580 (2018).

52. Tomiyama, M. et al. Mg-chelatase I subunit 1 and Mg-protoporphyrin IX methyltransferase affect the stomatal aperture in Arabidopsis thaliana. J. Plant Res. 127, 553–563 (2014).

53. Ye, W. et al. Identification of Genes Preferentially Expressed in Stomatal Guard Cells of Arabidopsis thaliana and Involvement of the Aluminum-Activated Malate Transporter 6 Vacuolar Malate Channel in Stomatal Opening. Front. Plant Sci. 12, 744991 (2021).

54. Jamali, K. et al. Automated model building and protein identification in cryo-EM maps. Nature 2024 628:8007 628, 450–457 (2024).

55. Pettersen, E. F. et al. UCSF ChimeraX: Structure visualization for researchers, educators, and developers. Protein Science 8, 70–82 (2020).

56. Le Guilloux, V., Schmidtke, P. & Tuffery, P. Fpocket: An open source platform for ligand pocket detection. BMC Bioinformatics 10, 168-(2009).

57. Smart, O. S., Neduvelil, J. G., Wang, X., Wallace, B. A. & Sansom, M. S. P. HOLE: A program for the analysis of the pore dimensions of ion channel structural models. J. Mol. Graph. 14, 354–360 (1996).

58. Kumar, S. et al. TimeTree 5: An Expanded Resource for Species Divergence Times. Mol. Biol. Evol. 39, (2022).

59. Su, D. et al. Large-Scale Phylogenomic Analyses Reveal the Monophyly of Bryophytes and Neoproterozoic Origin of Land Plants. Mol. Biol. Evol. 38, 3332–3344 (2021).

60. Guo, X. et al. Single-cell transcriptome reveals differentiation between adaxial and abaxial mesophyll cells in Brassica rapa. Plant Biotechnol. J. 20, 2233–2235 (2022).

61. Sun, G. et al. The maize single-nucleus transcriptome comprehensively describes signaling networks governing movement and development of grass stomata. Plant Cell 34, 1890–1911 (2022).

62. Saina, M. et al. A cnidarian homologue of an insect gustatory receptor functions in developmental body patterning. Nature Communications 2015 6:1 6, 6243-(2015).

63. Ødum, M. T. et al. DeepLoc 2.1: multi-label membrane protein type prediction using protein language models. Nucleic Acids Res. 52, W215–W220 (2024).

